# OmniK: Prediction of Lysine Post-Translational Modification States and Analysis of Cross-Talk Candidates Based on Multimodal Deep Learning

**DOI:** 10.64898/2026.12.02.770747

**Authors:** Jiahua Peng, Yingbo Fang, Muxuan Li, Yueming Xiao, Qiuting Qian, Zirui Wang, Yuan Qu, Jinliang Liu, Fu Rao, Jingjing Zhao, Make Zhao, Qiuxu Chen, Yuehai Ke, Ying Chi

## Abstract

Lysine post-translational modifications (PTMs) are critical regulators of protein function and metabolic homeostasis, dysregulation associates with cancer and neurodegeneration. While eight major lysine PTMs exist, current prediction methods treat them separately, limiting understanding of site-level modification states and cross-talk. We developed OmniK, a multimodal multi-task deep-learning model for joint prediction of eight lysine PTMs, trained on 140 reanalyzed mass spectrometry projects. OmniK achieves macro-averaged AUROC of 0.965 and 0.944–0.995 across eight species. We constructed LysPTM-StateDB (764,126 unique sites, 172,628 with multiple PTM states) and a perturbation-response dataset. Functional analysis reveals multi-modified proteins are predominantly enriched in mitochondrial and translation-related processes, revealing lysine modifications’ central role in energy metabolism and protein synthesis. Together, OmniK, LysPTM-StateDB and the dataset provide an integrated platform for understanding lysine PTM regulation and disease pathogenesis.

## Introduction

Post-translational modifications (PTMs) of lysine residues is one of the most widespread and functionally diverse mechanisms for protein regulation in eukaryotes. Acetylation (Kac), methylation (Kme), ubiquitination (Kub), SUMOylation (Ksumo), succinylation (Ksucc), crotonylation (Kcr), lactylation (Kla) and 2-hydroxyisobutyrylation (Khib), among others, fine-tune protein stability, localization, interactions and enzymatic activity, and participate in gene-expression control, signal transduction, metabolic reprogramming and epigenetic regulation^1,2^. As mass spectrometry matured, these modifications advanced from qualitative observation of individual proteins to systematic, cross-species and cross-tissue quantification, making the lysine PTMome a layer that links metabolic state to cellular function^3^.

Regulatory specificity depends not only on the modification type but on how modification states at the same protein, especially at the same or neighbouring sites, combine and influence one another. The TGF-β/Smad axis is a classic example, Smad7 acetylation protects it from Smurf1-related ubiquitin-mediated degradation^4^, whereas SET9-mediated K70 methylation promotes Arkadia-mediated degradation and can facilitate ubiquitination at the adjacent K64^5^. These studies suggest that lysine PTMs may act through site competition or through cascade regulation between neighbouring sites, with acetylation–methylation mutual exclusion at histone lysines as the classic paradigm^6,7^. Here, however, “crosstalk” chiefly denotes an analytical framework defined from the site-state perspective. We focus on potential associations between modification states at the same site and treat catalogue records and model predictions as candidate leads.

Although mass spectrometry has yielded extensive lysine PTM site data^8–12^, most studies remain focused on a single modification type, and systematic analysis of multi-type PTM-state relationships is limited. Computational methods range from predictors for single modification tasks to resources and models integrating several tasks. DeepMVP, for example, trains multiple PTM-prediction tasks on its reanalysed PTMAtlas^13^, whereas dbPTM, PLMD and PTMAtlas organise data by modification type or site, so unifying cross-source records into one state-level view still requires standardisation^13–15^. Our question is therefore not whether two modifications are co-recorded, but which predictable modification states a site can present and how they relate to perturbation response. We therefore integrate our reanalysis with public resources into a multi-task supervised dataset, bring perturbation response into state analysis, and correct observation-depth confounding in functional enrichment.

The core question addressed in this paper is: “What are the predictable modification states at a given site, and how do these states respond to perturbations?” Against this backdrop, we developed OmniK—a multi-task, multimodal deep learning framework for predicting lysine PTMs, and used it as the foundation to build an end-to-end pipeline, spanning from data and modeling to downstream analysis (Fig. 1a, b). This framework integrates the reanalysis of large-scale mass spectrometry data, features derived from sequences, structures, microenvironments, and local residue maps, joint learning across eight categories of lysine PTMs, as well as the mapping of site states and the analysis of responses to perturbations. At the data level, we performed a systematic re-analysis of 140 publicly available mass spectrometry datasets, identifying 162,278 high-confidence lysine modification sites. These encompass seven types of modifications: methylation, crotonylation, lactylation, 2-hydroxyisobutyrylation, succinylation, malonylation, and ADP-ribosylation. Given the limited number of sites for certain modifications—such as malonylation and ADP-ribosylation—we further integrated data from our own study, the PTMAtlas dataset (along with its associated labels) from the DeepMVP paper^13^, and resources from PLMD^14^ and dbPTM^15^ to construct a comprehensive supervised dataset covering eight distinct modification types.

**Fig. 1.**
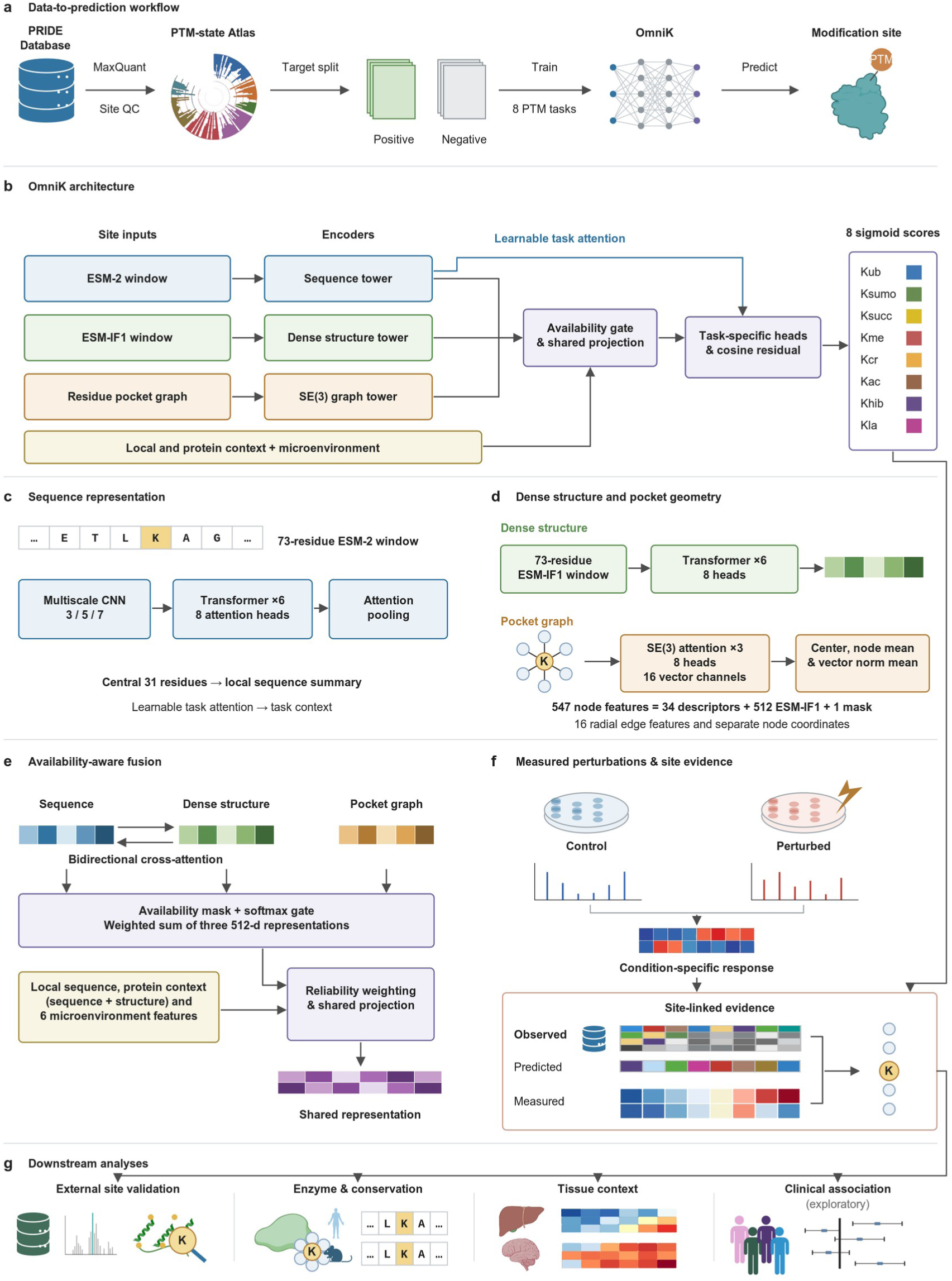
Overview of the study and the OmniK multimodal architecture. **a**, PRIDE mass spectrometry data undergo re-analysis via MaxQuant, site-level quality control, label harmonization, and data partitioning; these are then integrated into the PTM-state Atlas to construct an eight-task supervised dataset. **b**, The ESM-2 sequence tower, ESM-IF1 dense structural tower, and SE(3) pocket-graph tower utilize learnable task attention, availability-aware gating, and shared projections to output sigmoid scores for eight types of PTMs. **c**, The sequence tower encodes a 73-residue ESM-2 window using multi-scale convolutions (with kernel sizes of 3, 5, and 7) and a 6-layer, 8-head Transformer, extracting both a local summary of the central 31 residues and task-specific context. **d**, The dense structural tower encodes a 73-residue ESM-IF1 window. The pocket-graph tower employs a 3-layer, 8-head SE(3) attention mechanism with 16 vector channels, aggregating information from the central node, the mean of all nodes, and the mean of vector norms. Each node’s 547-dimensional input consists of a 34-dimensional descriptor, a 512-dimensional ESM-IF1 embedding, and a 1-dimensional availability flag; this is supplemented by coordinate data and 16-dimensional radial edge features. **e**, Bidirectional cross-attention and availability masking drive the fusion of the three 512-dimensional representations, further incorporating local sequence information, protein-level context, and a 6-dimensional microenvironment descriptor. **f**, A schematic illustration of the connection between treatment–control responses and evidence for specific sites (observed, predicted, or measured). **g**, A schematic of downstream analyses, including external site validation, investigation of enzymes and evolutionary conservation, tissue-specific context, and exploratory clinical associations.

To address this, we developed OmniK, a multimodal deep-learning framework that jointly predicts eight lysine PTM classes, asking which modification states a site can present and how they respond to perturbation. We reanalysed 140 public mass-spectrometry projects, obtaining 162,278 high-confidence lysine modification sites, and integrated them with the PTMAtlas dataset and annotations released by DeepMVP^13^, PLMD^14^ and dbPTM^15^ into a supervised dataset covering eight lysine PTM tasks.

The study proceeds in five parts. It presents a cross-source lysine PTM site resource, then OmniK, evaluated for joint prediction of eight lysine PTM classes from the site-state perspective, then the site-centric LysPTM-StateDB and perturbation-response dataset, compared for state coverage, functional association and condition-dependent response, then an extension to multi-modification hubs, clinical variation and drug-target mapping, and finally the TGF-β/Smad axis as a case study of organising disparate evidence into comparable, testable candidate mechanism leads.

## Results

### Study overview

The study has four connected layers (Fig. 1). The data layer reanalyses PRIDE mass-spectrometry projects with MaxQuant and combines public resources and candidate negatives into a supervised set for the site-centric PTM-state Atlas (Fig. 1a). The model layer fuses an ESM-2 sequence tower, an ESM-IF1 dense-structure tower and an SE(3) pocket-graph tower, emitting eight lysine modification scores in one forward pass (Fig. 1b-e). The state layer collapses every source record onto a site key of UniProt accession plus 1-based lysine position to give LysPTM-StateDB. The interpretation layer then links the atlas to perturbation response, structure, clinical variation and drug targets (Figs. 6–8).

### A large-scale, multi-modal lysine PTM site resource

To study lysine PTM state combinations systematically we built a multi-type site resource. Screening candidate PRIDE projects^16^ on experimental theme, species, enrichment strategy and raw-data availability yielded 1,633 RAW files in 142 modification-type-PXD combinations (140 unique PXDs) spanning seven modifications, methylation (Kme), crotonylation (Kcr), lactylation (Kla), 2-hydroxyisobutyrylation (Khib), succinylation (Ksucc), malonylation (Kmal) and ADP-ribosylation (ADPr), from human, mouse, rat and other model organisms (Fig. 2a,c). Each project was reanalysed independently with MaxQuant 2.7.5.0^17,18^ at 1% false discovery rate across PSM, protein and site levels, requiring site localization probability > 0.75 and, where available, FLR ≤ 0.0119. Deduplication left 162,278 high-confidence sites, from 2-hydroxyisobutyrylation 88,687 and crotonylation 42,741 to lactylation 11,319, succinylation 10,601, methylation 3,560, ADP-ribosylation 2,914 and malonylation 2,456 (Fig. 2a).

**Fig. 2.**
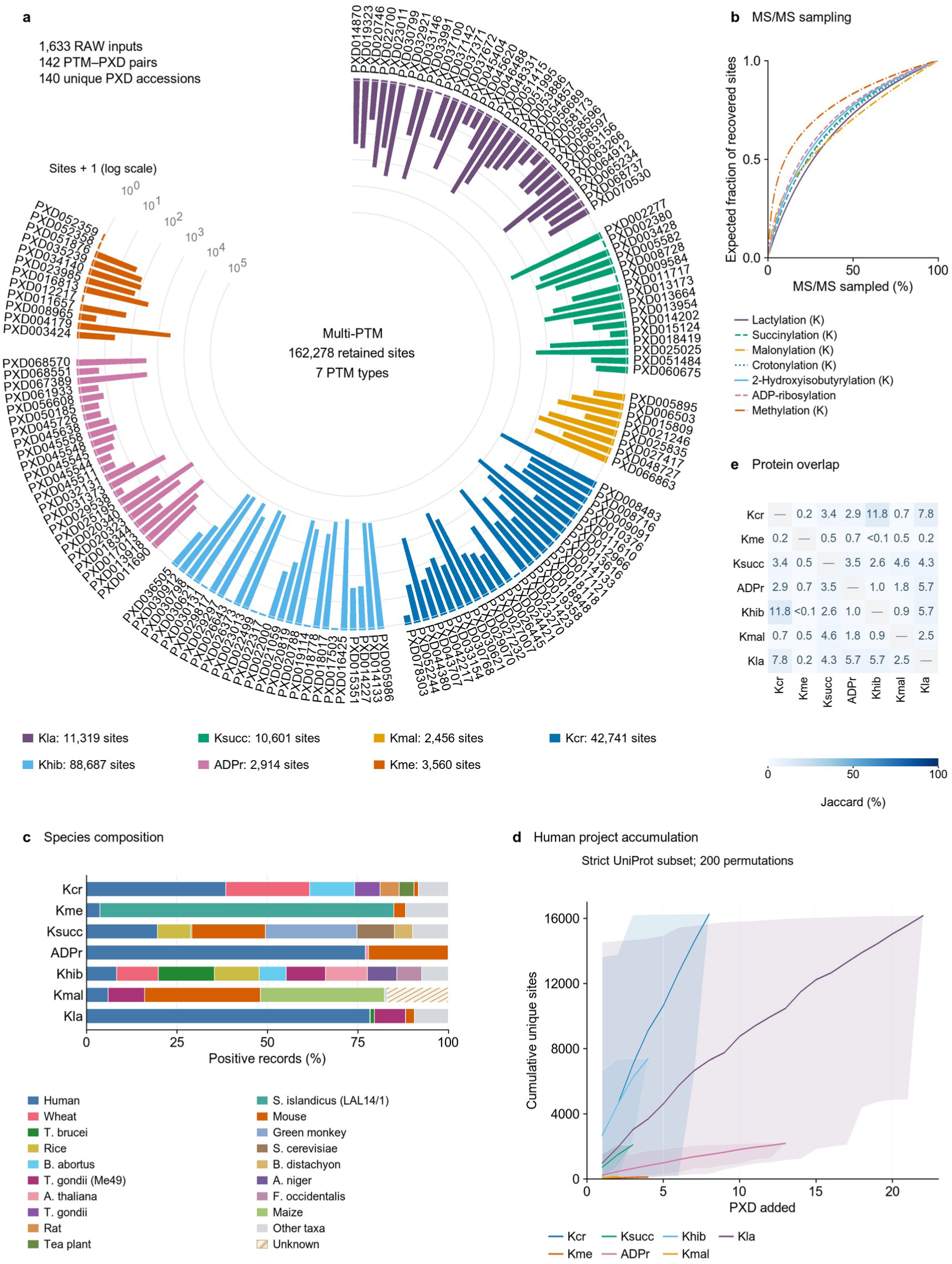
Construction of a lysine modification site resource, sampling coverage, and cross-modification overlap. **a**, 1,633 RAW files underwent standardized searching and quality control, resulting in 142 modification-type–PXD combinations, 140 unique projects, and 162,278 retained sites, covering seven categories of re-analyzed modifications. The circular bar plot is colored by PTM type, with each bar representing a modification-type–project combination; the radial scale is log10(number of sites + 1). **b**, Sampling ratio of MS/MS spectra versus the expected recovery ratio of sites. **c**, Species composition of the recorded positive sites for each modification type. **d**, Cumulative curve of human-derived sites as a function of the number of included projects. **e**, Pairwise Jaccard overlap of protein sets across the seven modification categories (values expressed as percentages). Task-specific PCA/t-SNE projections for pocket profiles, sequences, structures, and microenvironments are provided in Supplementary Figs. 1–4.

The resource remains sparse, site recovery rising then flattening with spectrum sampling and the seven modification curves not coinciding (Fig. 2b), human sites showing diminishing returns as projects accumulate (Fig. 2d) and the classes barely overlapping at protein level, with all pairwise Jaccard indices below 12% and most below 6% (Fig. 2e). It is thus diverse enough to support multi-task learning, and its sparsity bounds the claims that follow.

We cached four representations (Supplementary Figs. 1–4), sequence as 1,280-dimensional ESM-2 embeddings of the 73 residues around each site plus the central 31-residue context^19,20^, structure as 512-dimensional ESM-IF1 residue embeddings of backbone coordinates, microenvironment as six local physicochemical descriptors, and a pocket graph with neighbouring residues as nodes encoded by geometric coordinates, residue descriptors and ESM-IF1^21–25^. For each task we took 10,000 feature-complete sites (5,000 positives, 5,000 candidate negatives) for PCA and t-SNE (Supplementary Figs. 1–4). Positive and negative points overlapped heavily with no clean single-modality separation, and the first two principal components carried the highest variance for the microenvironment, next the graph and lowest for sequence and structure, so the projection describes feature distribution only and each modality’s incremental value is settled by ablation below.

### OmniK for joint prediction of eight lysine PTM classes

With the site resource in place we trained OmniK, a multi-task model predicting eight lysine PTM classes jointly, moving the question from whether a site is modified to which class it carries (Fig. 3). Labels came from our reanalysed data, the PTMAtlas dataset and annotations released with DeepMVP^13^, and PLMD^14^ and dbPTM^15^ with our data (succinylation). Mass-spectrometry identifications and public records were positives, candidate negatives followed the DeepMVP rules, and sites seen by no source were unknown and excluded from loss and metrics. Collapsing records onto a site key of accession plus 1-based position into a multi-label matrix and partitioning proteins disjointly by sequence and structure gave training, validation and test sets of 1,666,028, 210,344 and 209,846 site records across 105,682, 13,652 and 13,439 non-overlapping protein identifiers (Supplementary Tables S1 and S3).

**Fig. 3.**
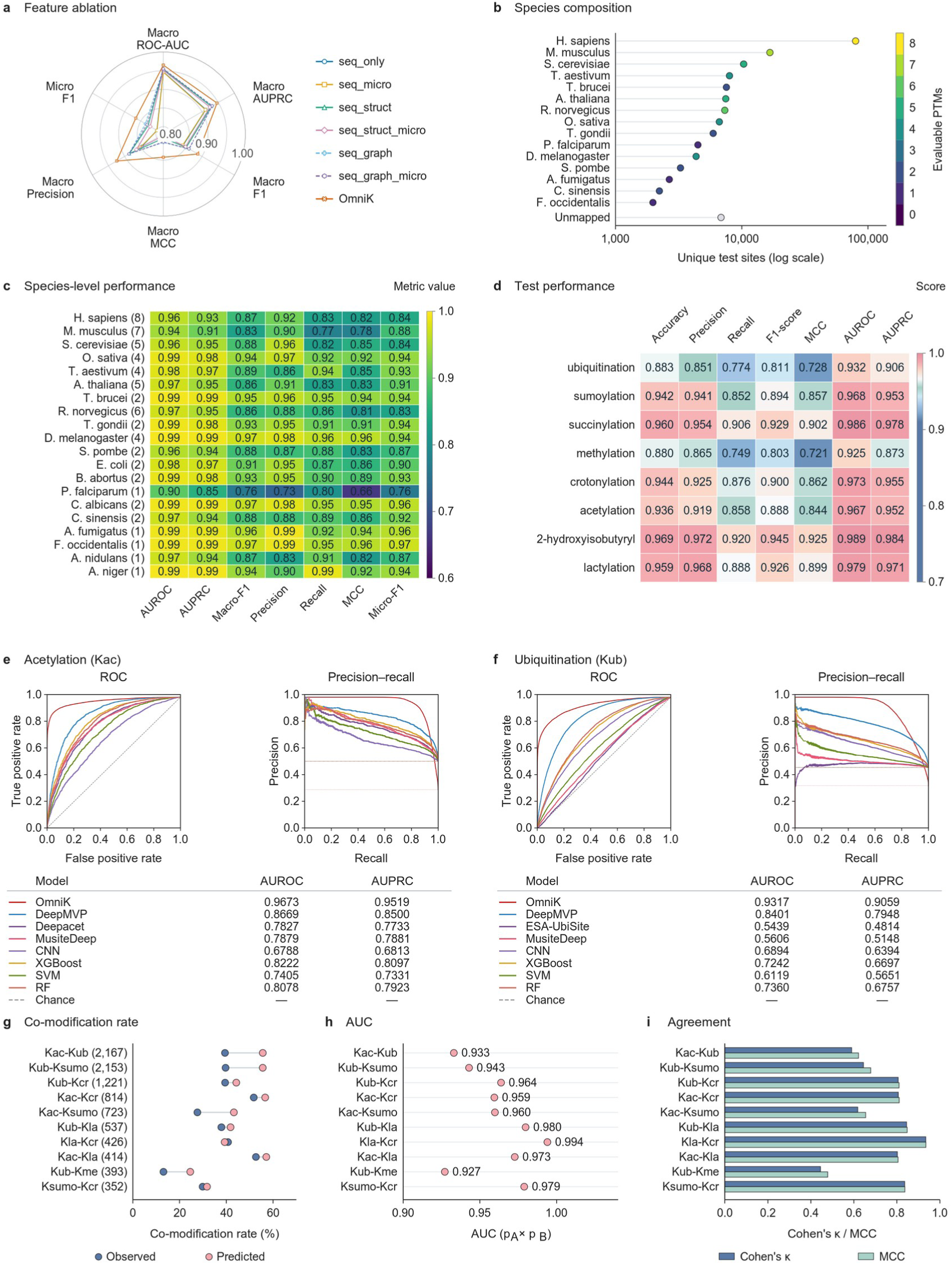
OmniK feature ablation, multi-species discrimination performance, and joint prediction of co-occurring modifications at the same site. **a,** Radar chart showing the performance of OmniK and six ablation configurations; the six axes represent macro-averaged AUROC, AUPRC, F1, MCC, Precision, and micro-F1. **b,** Top 15 identified species (ranked by the number of unique sites) and an “unmapped” group; the x-axis represents the log-transformed number of sites, and the color of each point indicates the number of evaluable PTM types. **c,** Summary of seven performance metrics for 20 identified species; the number of evaluable PTM types for each species is shown in parentheses. **d,** Seven performance metrics—Accuracy, Precision, Recall, F1, MCC, AUROC, and AUPRC—across eight task categories. Panels **b–d** are based on a protein-level, mutually exclusive test set. **e, f,** ROC and PR curves, along with AUROC/AUPRC values by method, for acetylation and ubiquitination; details regarding the methods and evaluation scope are provided in the comparative analysis documentation. **g,** Comparison between the observed co-occurrence frequency of ten PTM pairs (from the catalog) and the frequency of joint predictions by the model; the number of available sites for each pair is shown in parentheses. **h,** AUC calculated using the product of probabilities from two task heads p_A_ ×p_B_ as the score. **i**, Cohen’s κ and MCC between the binarized joint predictions and the catalog labels. The joint score characterizes the discrimination of modification states at the same site. Task-specific 5-fold cross-validation curves are provided in Extended Data Fig. 2 and Supplementary Fig. 5. Comparisons of methods for the remaining six modification types are shown in Extended Data Fig. 1.

On an independent test set disjoint from the training proteins, the graph-structure configuration reached AUROC 0.925-0.989 and AUPRC 0.873-0.984 across the eight tasks in one forward pass (micro-F1 0.865, macro-F1 0.887, macro-AUROC 0.9649 and macro-AUPRC 0.9465, Fig. 3d), highest for Khib and Ksucc and lowest for Kub and Kme, and outperformed all baselines, DeepMVP, XGBoost, random forest, Deepacet and ESA-UbiSite, each retrained in its original framework on our splits and evaluated on the same test set (Fig. 3e,f and Extended Data Fig. 1).

Ablation across six input configurations (F0-F5) located the source of this power (Fig. 3a and Supplementary Table S15). Sequence alone gave macro-AUROC/AUPRC 0.947/0.912, the microenvironment added no gain, dense structure raised this to 0.954/0.929 and the pocket graph to 0.955/0.932, whereas full OmniK reached 0.965/0.946 (macro-F1 0.887, MCC 0.842), so the gain reflects the full configuration rather than any single modality.

Against per-class single-task models on the same feature store and split (Supplementary Methods, section S8.7 and Extended Data Table 1), joint training gave a higher AUROC on seven classes, the exception being ubiquitination (0.9321 to 0.9317), and improved AUPRC, F1 and MCC on all eight, lifting macro AUROC from 0.9253 to 0.9649, AUPRC from 0.8742 to 0.9465, macro-F1 from 0.7936 to 0.8870 and MCC from 0.7074 to 0.8422. Gains were inversely related to positive count, the small lactylation (2,241), succinylation (1,503) and methylation (1,572) tasks gaining ΔF1 of +0.216, +0.189 and +0.114 against +0.005 and +0.012 for positive-rich ubiquitination (28,835) and acetylation (19,841).

The test set mapped to 106 named species or groups (Fig. 3b,c). Across the eight named species with at least four evaluable classes, macro-AUROC was 0.944-0.995 and macro-F1 0.824-0.971 (human 0.959/0.870 across 75,663 sites, mouse 0.944/0.824, rat 0.971/0.862, S. cerevisiae 0.967/0.889, wheat 0.980/0.883, A. thaliana 0.972/0.865, rice 0.986/0.944 and fly 0.995/0.971), so the model is not human-specific.

Because OmniK emits eight probabilities per residue in parallel, the product of any two heads (A, B) serves as a co-modification score. Across ten PTM pairs the score reached AUC 0.927-0.994 (Fig. 3g,h), highest for lactylation-crotonylation (0.994), then ubiquitination-lactylation (0.980), SUMOylation-crotonylation (0.979) and acetylation-lactylation (0.973), and lowest for ubiquitination-methylation (0.927), and binarised scores reproduced the observed co-modification rates in magnitude and ranking.

To evaluate OmniK’s cross-species zero-shot generalisation capability, we excluded all records of Saccharomyces cerevisiae, Drosophila melanogaster, Arabidopsis thaliana, Escherichia coli, Aspergillus niger and Bacillus subtilis from both the training and validation sets, and retrained the model for 50 epochs using data from the remaining species. The model was evaluated on the six held-out species using a threshold of 0.5. 21 species–PTM combinations had both known positive and negative labels, covering 7 PTM classes, 171,023 sites and 231,562 known site–PTM pairs. Overall, OmniK achieved a macro-F1 of 0.8642, a macro-AUROC of 0.9566, a macro-AUPRC of 0.9386, and a pooled micro-F1 of 0.8580, indicating that the model retained strong predictive performance in species not involved in supervised training and validation, demonstrating good cross-species zero-shot transfer capability (Extended Data Table 2).

### LysPTM-StateDB as a site-centric modification-state atlas

To convert lysine PTM records from different sources into comparable site-state sets we built LysPTM-StateDB and compared it with standardised snapshots of PTMAtlas, PLMD and dbPTM (Fig. 4), using exact UniProt accession plus 1-based lysine position as the site key and exact accession as the protein key, over the deduplicated single-PTM set and the multi-PTM-state set (at least two PTMs). The all-species snapshot holds 764,126 unique annotated sites (172,628 multi-state) and the human subset 400,906 (143,284 multi-state), led by Kac+Kub (∼34,700), Kub+Ksumo (15,100) and Kac+Ksucc (10,000) (Fig. 4a).

**Fig. 4.**
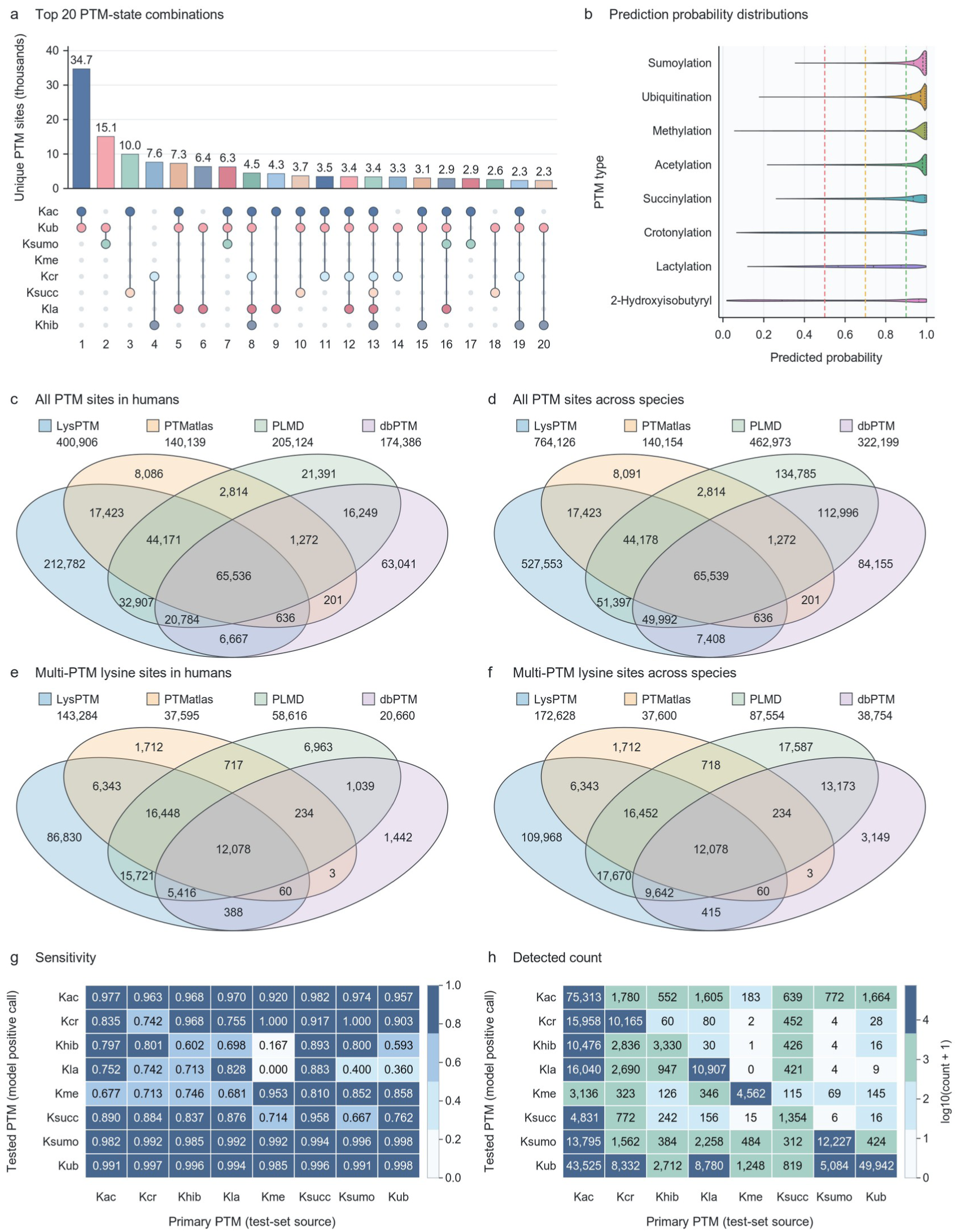
Analysis of PTM-state combinations, database coverage, and model cross-prediction in LysPTM-StateDB. **a**, The 20 most frequent PTM-state combinations; bar heights represent the number of unique sites, and the dot matrix indicates the constituent modifications. **b**, Probability distributions for the eight-task predictions, evaluated on an independent set of states (excluding proteins and sites used for training, validation, or testing). Vertical dashed lines mark probability thresholds of 0.5, 0.7, and 0.9. **c–d**, The union of all PTM site types (after removing duplicates) for humans and all species, respectively. **e–f**, Sets of multi-state sites for humans and all species, respectively. In panels **c–f**, comparisons are performed at the site level (using protein accession + 1-based coordinates) across LysPTM-StateDB, PTMAtlas, PLMD, and dbPTM. Numbers in the regions represent counts of mutually exclusive sets; the areas of the ellipses are not scaled according to these counts. Comparisons at both the site and protein levels for individual modifications are provided in Extended Data Fig. 3 and Supplementary Figs. 6–8 (where “DeepMVP” refers to the PTMAtlas snapshot used in that study). **g–h**, 8 × 8 cross-prediction analysis on the independent state set. Columns represent reference site sets known to carry a specific modification, while rows represent the modifications predicted by the model. In panel **g**, the denominator is the number of sites in a given column (reference set) that are also documented to carry the modification corresponding to the row; the numerator is the subset of these sites for which the model correctly predicted the presence of the row-specific modification. The diagonal values represent the recall for the same modification: 0.977, 0.742, 0.602, 0.828, 0.953, 0.958, 0.996, and 0.998 for Kac, Kcr, Khib, Kla, Kme, Ksucc, Ksumo, and Kub, respectively. Panel h displays the corresponding absolute counts of positive predictions, color-coded by log10(count + 1), with the raw counts shown within each cell.

Coverage differed markedly. Human single-PTM unions were 400,906 (LysPTM-StateDB), 140,139 (PTMAtlas), 205,124 (PLMD) and 174,386 (dbPTM) (Fig. 4c), and 764,126, 140,154, 462,973 and 322,199 for all species (Fig. 4d), with multi-PTM-state sets of 143,284, 37,595, 58,616 and 20,660 for human (Fig. 4e) and 172,628, 37,600, 87,554 and 38,754 for all species (Fig. 4f). In all four panels LysPTM-StateDB gives the largest and clearly complementary coverage, its unique part arising mainly from uniform reanalysis of public mass-spectrometry data (Extended Data Fig. 3 and Supplementary Figs. 6–8). Applied to sites outside the training, validation and test splits, OmniK gave diagonal agreement of 0.602-0.998, at least 0.74 for all but 2-hydroxyisobutyrylation (0.602) and near 1.00 for SUMOylation and ubiquitination (Fig. 4g,h).

### Functional association of exact PTM states and observation-depth correction

With the atlas built we tested its functional interpretability. Mapping exact PTM-state combinations onto protein-level modules and testing enrichment at the level of module-member proteins (Fig. 5a, Extended Data Fig. 4 and Supplementary Figs. 9–13), six translation-related modules showed distinct patterns, cytoplasmic translation reaching 19.9-fold for eight-class combinations and RNA binding 14.0-fold for seven-class combinations (Kac/Kcr/Khib/Kla/Kme/Ksumo/Kub) and 7.7-fold for eight-class combinations.

**Fig. 5.**
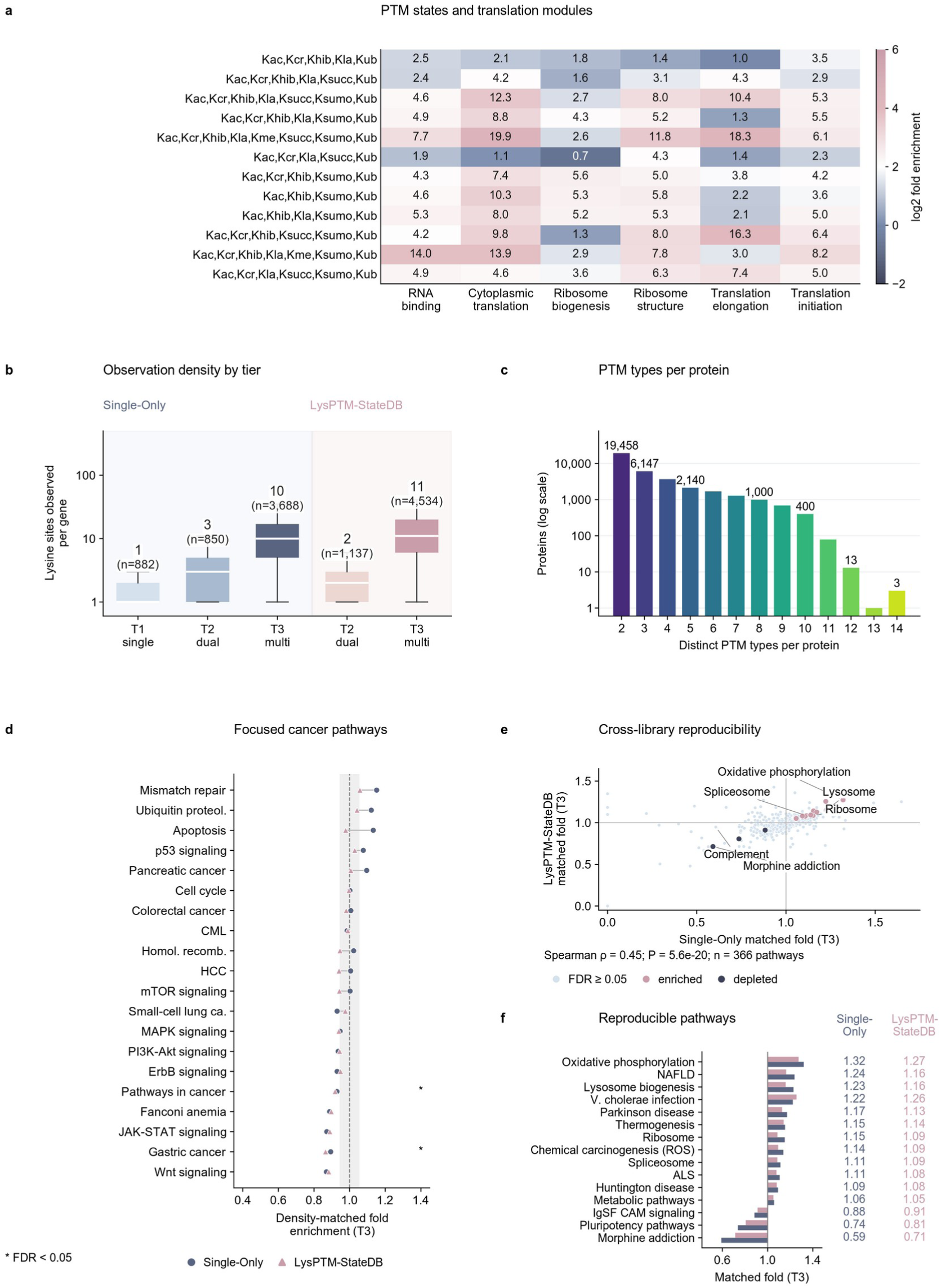
Functional associations of precise PTM states and correction for observation depth. **a**, Protein-level enrichment of 12 precise PTM state combinations across six categories of translation-related modules; the color scale represents log2 fold enrichment, with raw fold-change values displayed within the cells. **b**, Number of observed sites for genes mapped to human KEGG pathways, grouped by hierarchical category. “Single-only” serves as a reference snapshot comprising eight modification categories, where T1, T2, and T3 denote proteins with one, two, and three or more modification categories, respectively; the multi-state subset used in LysPTM-StateDB includes T2 and T3. Box plots show the interquartile range (IQR) with the median marked; whiskers extend to the furthest observations within 1.5 times the IQR, and outliers are omitted. Median values and gene counts are annotated above each box. **c**, Distribution of the number of modification categories per protein among 36,617 proteins in the multi-state snapshot; 53.1% of these proteins exhibit exactly two modification categories, with the snapshot encompassing 19 distinct modification types. **d**, Density-corrected enrichment fold-changes for 20 cancer-related signaling pathways (T3 category). Blue circles represent “single-only,” while pink triangles represent “LysPTM-StateDB.” Asterisks indicate a Benjamini-Hochberg (BH) FDR < 0.05, and the gray shaded area denotes a reference range of 0.95–1.05. **e**, Cross-database comparison of 366 pathways that could be evaluated in both datasets (Spearman ρ = 0.45, P = 5.6 × 10^-20^). **f**, Pathways (n = 15) meeting the FDR < 0.05 threshold in both databases; bars and the adjacent numbers indicate density-corrected fold-changes. For a comprehensive heatmap of precise state-based functional associations, see Extended Data Fig. 4 and Supplementary Figs. 9–13; for diagnostic assessments of the correction method and sensitivity analyses, see Extended Data Fig. 5.

Comparing enrichment across tiers directly, however, introduces a confounder, observation depth, because proteins measured more often are more likely to be recorded with several modifications and assigned to a higher tier. Figure 5b shows this co-variation on genes mapped to human KEGG pathways, where in the Single-Only reference snapshot the median per-gene site count was 1 for tier T1 (n = 882), 3 for T2 (n = 850) and 10 for T3 (n_PTM ≥ 3, n = 3,688), against 2 and 11 in the LysPTM-StateDB multi-state snapshot for T2 (n = 1,137) and T3 (n = 4,534). By accession, 19,458 of 36,617 proteins (53.1%) in the multi-state snapshot recorded exactly two modification types, with a maximum of 14 (Fig. 5c).

Equal-count rank stratification on per-gene observed site counts within each library, with Mantel-Haenszel pooling of the common effect (fold_adj)^26,27^, removed the confounder. Among 20 focused cancer-signalling pathways the KEGG cancer pathway (hsa05200) was mildly depleted in both libraries (0.93/0.92) and the cell-cycle, PI3K-Akt, MAPK, mTOR and p53 axes showed no positive enrichment. Over 366 shared pathways, the depth-corrected enrichment had a Spearman ρ of 0.45 (P = 5.6 × 10^-20^). The 15 pathways with library-internal FDR < 0.05 collapsed into 10 non-redundant modules, the most robust signal at the mitochondrial-translation machinery, oxidative phosphorylation fold_adj = 1.32/1.27 and ribosome 1.15/1.09 (Fig. 5d), consistent with Fig. 5a.

### A perturbation-response atlas and tissue-dependent PTM plasticity

A static site-state atlas shows only catalogue co-occurrence and cannot say which direction a site moves under a treatment. Integrating perturbation-response observations from 131 independent sources gave an atlas of 120 projects, 568 comparisons, 20,186 proteins and 22 tissue systems (Fig. 6), a 2,363,865-site by 36-column table in which 2,008,306 of 2,348,177 finite-effect observations (85.5%) mapped by accession and 1-based position to LysPTM-StateDB site keys. Coverage concentrates in ubiquitination (1,112,328) and acetylation (1,013,191), about 90% of the library, and directionality is not one-way, UP and DOWN counts being comparable within a perturbation type (Fig. 6f,g).

**Fig. 6.**
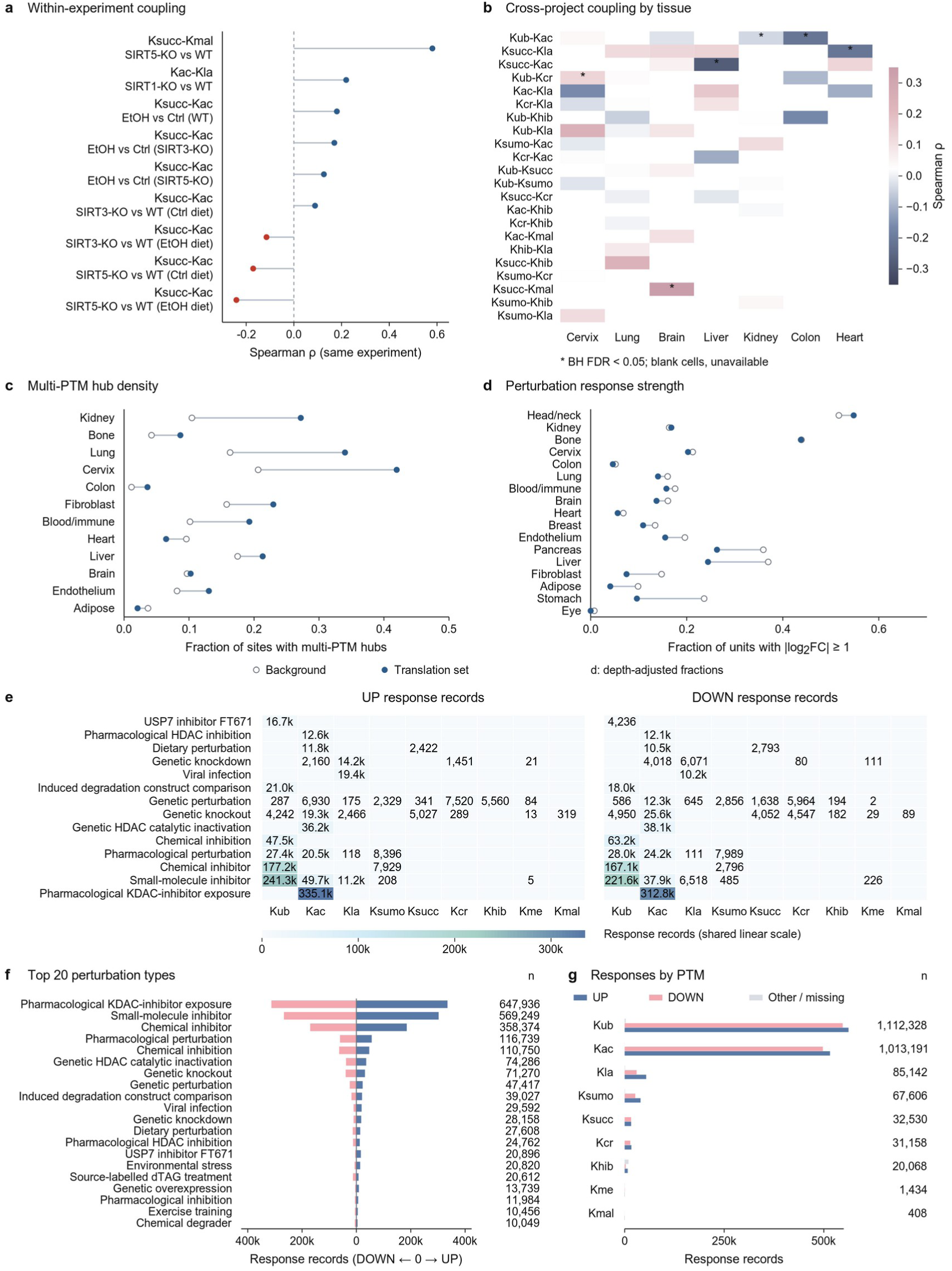
Perturbation response profiles and tissue-dependent PTM plasticity. **a**, Nine co-occurring coupled units—defined as sharing the same perturbation, comparison, and at least 20 common sites—are shown. Data points represent Spearman’s ρ calculated within individual experiments (blue for positive, red for negative; gray lines indicate the zero reference). Five of these meet the criterion of BH FDR < 0.05. **b**, Tissue-aggregated coupling matrix across projects, displaying 45 evaluable units for 22 PTM pairs across 7 tissues (the full analysis encompasses 14 tissues and 53 units). Colors represent ρ (scaled to a range of ±0.35); asterisks denote BH FDR < 0.05, and blank spaces indicate non-evaluable units. **c**, Proportion of multi-modified hub sites within the “translational machinery” gene set versus a background gene set, across 12 tissues. **d**, Proportion of strongly responsive units (|log2FC| ≥ 1; proportions are depth-corrected) for the two gene sets across 17 tissues. In panels **c** and **d**, open circles represent the background set, while solid circles represent the translational machinery; lines connect the two proportions for each tissue. **e**, Number of “UP” and “DOWN” response records across 14 perturbation categories and 9 PTM types. Both heatmaps share a linear color scale; values within cells represent record counts (“k” denotes thousands). **f**, The 20 perturbation categories with the highest number of records; “DOWN” responses are shown on the left, “UP” on the right, with total record counts listed in the rightmost column. **g**, Response counts for 9 PTM types, with colors distinguishing “UP,” “DOWN,” and “other/missing” categories; total record counts for each PTM type are shown on the right. Directional labels do not imply statistical significance. Extended Data Fig. 6 provides further breakdowns regarding mapping coverage, project-level distributions, and tissue-specific coupling.

Under strict within-project, within-comparison, shared-site semantics only 9 coupling units met the synchronous-correlation conditions (shared sites n ≥ 20, from PXD012089, PXD034275 and PXD050147), 5 passing FDR < 0.05 (Fig. 6a). A two-arm liver comparison (PXD012089) showed a sign reversal, Ksucc-Kac coupling positive in the wild-type and SIRT3-knockout arms (ρ = +0.180 and +0.170, FDR = 0.030) and negative in the two SIRT5-knockout arms (-0.171, FDR = 0.030, and -0.241, FDR = 0.0017). The strongest synchronous coupling was Ksucc-Kmal in brain/CNS SIRT5 knockout (ρ = +0.580, n = 206, FDR = 5.4 × 10^-19^, PXD034275).

Pushing the coupling test to tissues revealed heterogeneity in coupling strength, 53 of 308 pair-by-tissue units meeting the shared-site requirement across 22 PTM pairs and 14 tissue labels (Fig. 6b and Extended Data Fig. 6c,d), with significant Cochran Q for Ksucc-Kac (P = 1.8 × 10⁻¹⁶), Ksucc-Kla (1.6 × 10⁻⁶), Kac-Kla (7.6 × 10⁻⁵), Kub-Kac (5.7 × 10⁻⁵) and Kub-Kcr (4.2 × 10⁻⁴). At the bulk level, multi-modification load and perturbation amplitude decoupled in opposite directions (Fig. 6c,d), the translation-machinery gene set being enriched for multi-modification hub sites after depth correction in 7 of 12 testable tissues, most strongly in kidney (OR = 2.65), bone/osteosarcoma (2.60) and lung (2.59), while significant perturbation-intensity differences stayed below background (liver 0.502, FDR = 2.4 × 10⁻¹²).

### A perturbation co-response-driven high-confidence candidate interaction network

To test whether perturbation co-response yields testable interaction candidates we built an upstream human candidate set from proteins co-occurring in the same comparison (337,198 pairs, 2,015 proteins), the scoring set in Fig. 7 holding 336,811 unique unordered pairs and 2,014 proteins, 78,367 co-occurring in ≥ 5 comparison records. Scoring with a pretrained LNGCN ensemble (a distance-aware continuous-time graph model, not retrained here)^28^, and tightening to pairs with ≥ 5 comparison records, ≥ 3 independent PXD projects and LNGCN score ≥ 0.85 gave 847 pairs, the high-confidence candidate interaction network (HCIN, 279 proteins, Fig. 7a). Of these edges, 711 (83.9%) matched known interactions in STRING v12.0 at combined score ≥ 400, and BioGRID 5.0.263 and IntAct added physical evidence for 20 of the remaining 136, so 731/847 (86.3%) have at least one external database support.

**Fig. 7.**
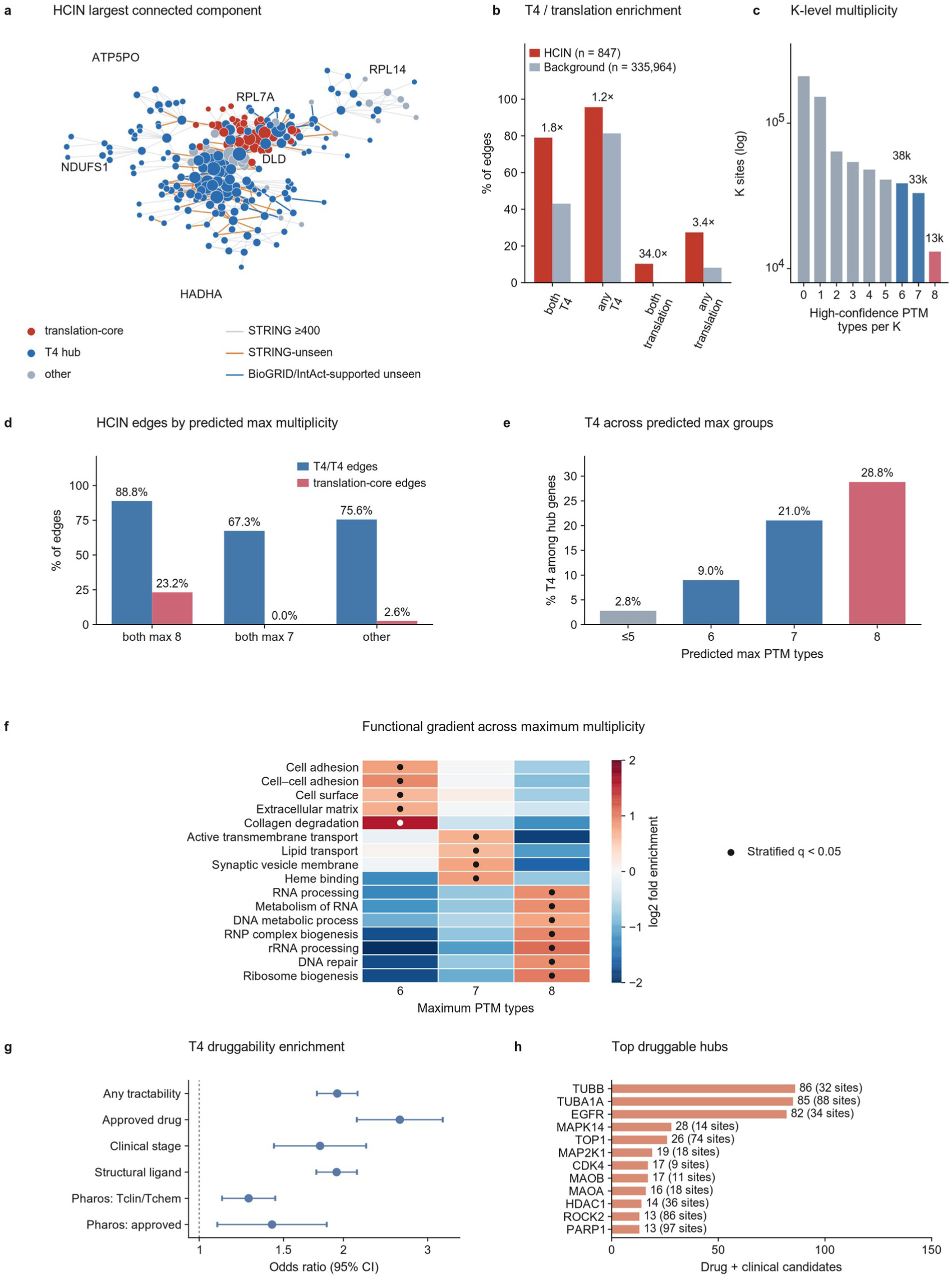
Perturbation-based co-response identifies candidate interactions, predicts modification multiplicity, and highlights druggable hubs. **a,** The largest connected component of the HCIN (219 proteins, 804 edges; the full HCIN comprises 279 proteins and 847 edges). Pink, blue, and gray nodes represent the “translation-core,” “T4 hubs,” and other proteins, respectively; node size is scaled by degree. Light gray, orange, and dark blue edges represent interactions supported by STRING (score ≥400), interactions not found in STRING (but with a score ≥400 in our analysis), and interactions supported by BioGRID/IntAct, respectively. **b,** The proportion of T4 and “translation-core” edges in the HCIN compared to a background set of 335,964 candidate pairs; values above the bars indicate fold enrichment. **c,** High-confidence predicted modification multiplicity for 653,729 lysine sites, with 38,600, 33,063, and 13,079 sites classified as categories 6, 7, and 8, respectively. **d,** The proportion of T4/T4 and T4/translation-core edges in the HCIN, grouped by the highest predicted modification multiplicity of the two constituent proteins. **e,** The distribution of T4-classified proteins among 11,648 hub genes, plotted against their highest predicted modification multiplicity. **f,** Functional enrichment for groups with a maximum multiplicity of 6, 7, or 8; the color scale represents log2-fold enrichment, and black dots indicate a stratified q-value < 0.05. **g,** Odds ratios (OR) and 95% confidence intervals (CI) for six druggability endpoints, comparing T4 proteins to T1–T3 proteins (matched by observed depth). **h,** Druggable hubs ranked by the total number of associated drugs and clinical candidates; numbers in parentheses indicate the count of multiply-modified sites identified in our catalog. “T4” is defined based on empirical observations (proteins containing at least one site with ≥6 types of modifications), while “predicted max” refers to the highest confidence category assigned to any site within a protein by our model; these are measured independently. Additional evidence and clinical data are provided in Extended Data Fig. 7 and 8.

HCIN is strongly enriched for T4 ultra-high-order hubs and the translation machinery (Fig. 7b). Against 335,964 non-HCIN candidate pairs, edges with both ends T4 accounted for 79.0% of HCIN (background 43.0%, fold = 1.84, Fisher P = 4.3 × 10^-101^) and edges with both ends translation-core for 10.3% (0.30%, fold = 34.0, P = 5.5 × 10^-99^). After stratifying by maximum degree and permuting 5,000 times, the observed-to-expected ratios were 1.37× and 27.7× (empirical P = 2 × 10^-4^), so the enrichment is not driven by high degree or abundance alone. Auditing the 136 STRING-unseen candidates (Extended Data Fig. 7a) left 67 high-priority candidates (11 with STRING combined score 0, labelled P1, and 56 at STRING 150-399, labelled P2), all with at least one T4 end (Extended Data Fig. 7b).

### Predicted-multiplicity tiers reveal functional heterogeneity and the origin of the ultra-high-order hub signal

To extend multi-modification analysis from experimentally recorded sites to the human proteome we applied OmniK across all scorable lysine sites. Mapping sequence fragments back to reference coordinates and deduplicating covered 653,729 lysine sites in 20,332 proteins, 99.70% of the 655,685 reference lysines. A score above both the frozen validation threshold for that task and 0.9 counted as high-confidence, and the number of such classes at a site defined its predicted multiplicity. Among gene-symbol-merged representative proteins (≥ 10 predicted lysines, ≥ 90% coverage) we stratified by the highest predicted multiplicity (max 6, 7, 8, with max 0-5 as reference). Predicted multiplicity measures candidate potential, not occupancy, and does not imply co-occupancy on one molecule.

The 6/7/8 split showed that ≥ 6-class hubs are not functionally homogeneous (Fig. 7c). Of 653,729 lysines, 84,742 (12.96%) reached ≥ 6 classes, 38,600, 33,063 and 13,079 at 6, 7 and 8 classes, across 16,851 proteins, and qualified representative proteins numbered 2,550, 6,397 and 5,698. Median pLDDT rose 88.6, 91.1 and 90.8 from 6 to 8 classes, and the tiers diverged functionally (Fig. 7f). Max 6 enriched cell adhesion and extracellular matrix (196/720, fold = 1.77, tier-stratified q = 5.0 × 10^-10^), max 7 active transmembrane and lipid transport (240/368, fold = 1.63, q = 5.9 × 10^-16^) and max 8 RNA processing, DNA repair and ribosome biogenesis (500/736, fold = 1.90, q = 8.2 × 10 ^-52^), the max 8 versus max 7 contrast being the most robust.

To test whether the HCIN T4/translation signal is driven by the max8 subset we stratified the 847 HCIN edges by the predicted max tier of both ends (Fig. 7d and Extended Data Fig. 7c). Among the 340 both-max8 edges T4/T4 accounted for 88.8% and translation-core for 23.2%, versus 67.3% and 0% for the 196 both-max7 edges. Relative to other edges, both-max8 edges had T4/T4 OR = 3.03 (95% CI 2.05-4.48) and translation-core OR = 18.9 (8.99-39.7). Within this subset, all both-max8 edges were Ksumo⁺ and all both-max7 edges Ksumo⁻. Across all 11,648 hub genes the T4 proportion rose with predicted max (2.8% at max ≤ 5, 9.0% at max 6, 21.0% at max 7, 28.8% at max 8), yet T4 is not synonymous with max8.

### Small-molecule druggability of multi-modification hubs

If clinical variation asks whether hubs fall on disease proteins, drug-target resources ask whether they fall on small-molecule-intervenable proteins. Linking 11,648 multi-modification hub genes to Open Targets and Pharos (11,181 and 11,106 genes resolved) and comparing ultra-high-order hubs (T4, n = 2,520) with the rest (T1-T3, n = 9,128) after observation-depth matching (Fig. 7g,h and Extended Data Fig. 7d,g,h)^29,30^, the raw approved-drug fraction rose from 4.31% at T1 to 8.73% at T4 and structure-based ligandability from 21.20% to 43.41%, while in Pharos Tclin rose from 3.35% to 3.85%, Tchem from 9.47% to 15.08% and the least-studied Tdark fell from 17.68% to 3.89%.

After depth-matched stratification and Mantel-Haenszel pooling, all six druggability endpoints favoured T4 over T1-T3 (Fig. 7g). Any druggability label gave an odds ratio of 1.94 (95% CI 1.76-2.14), approved drug 2.62 (2.13-3.22), structure-based ligandability 1.94 (1.76-2.14), clinical stage 1.79 (1.43-2.23), Pharos Tclin or Tchem 1.27 (1.12-1.44) and Pharos Tclin 1.42 (1.09-1.85). After removing family redundancy, top hubs concentrated in the cytoskeleton, protein kinases and epigenetic regulation (Fig. 7h), led by TUBB (86 candidates, 32 multi-modification sites), TUBA1A (85, 88), EGFR (82, 34), MAPK14 (28, 14), TOP1 (26, 74), HDAC1 (14, 36) and PARP1 (13, 97).

Clinical variation followed a different pattern (Extended Data Fig. 8). Ten TCGA cohorts reported hub lysines, but conditional site comparisons and two survival comparisons showed no significant association, and ClinVar raw hit rates were 8.37% versus 6.13% for multi-state versus other lysines but close between multi- and single-state sites (8.16% versus 7.87%), with no gene-level enrichment of pathogenic variants in ultra-high-order hubs. The results thus support cross-resource localization of candidate sites rather than establishing catalogue hubs as pathogenic-variant hotspots.

### Hierarchical regulation of the TGF-β/Smad axis by multiple lysine modifications

These analyses characterised model power, catalogue structure and coupling direction separately, leaving whether the site-state view reaches a concrete signalling pathway. TGF-β/Smad suits this, a fibrotic core axis whose signalling strength depends on the chemistry of a few lysine sites. We selected 10 candidate sites (SMAD7 K64/K70, SMAD4 K45/K113/K507/K37 and TGFBR1 K391/K443/K449/K490). SMAD7 K64/K70 acetylation, K70 methylation and SMAD4 K45 acetylation are explicitly reported and interpreted per their original studies^4,5,31^, whereas the remaining sites are candidate analyses from catalogue records and model outputs rather than verified mechanisms (Fig. 8a-h).

**Fig. 8.**
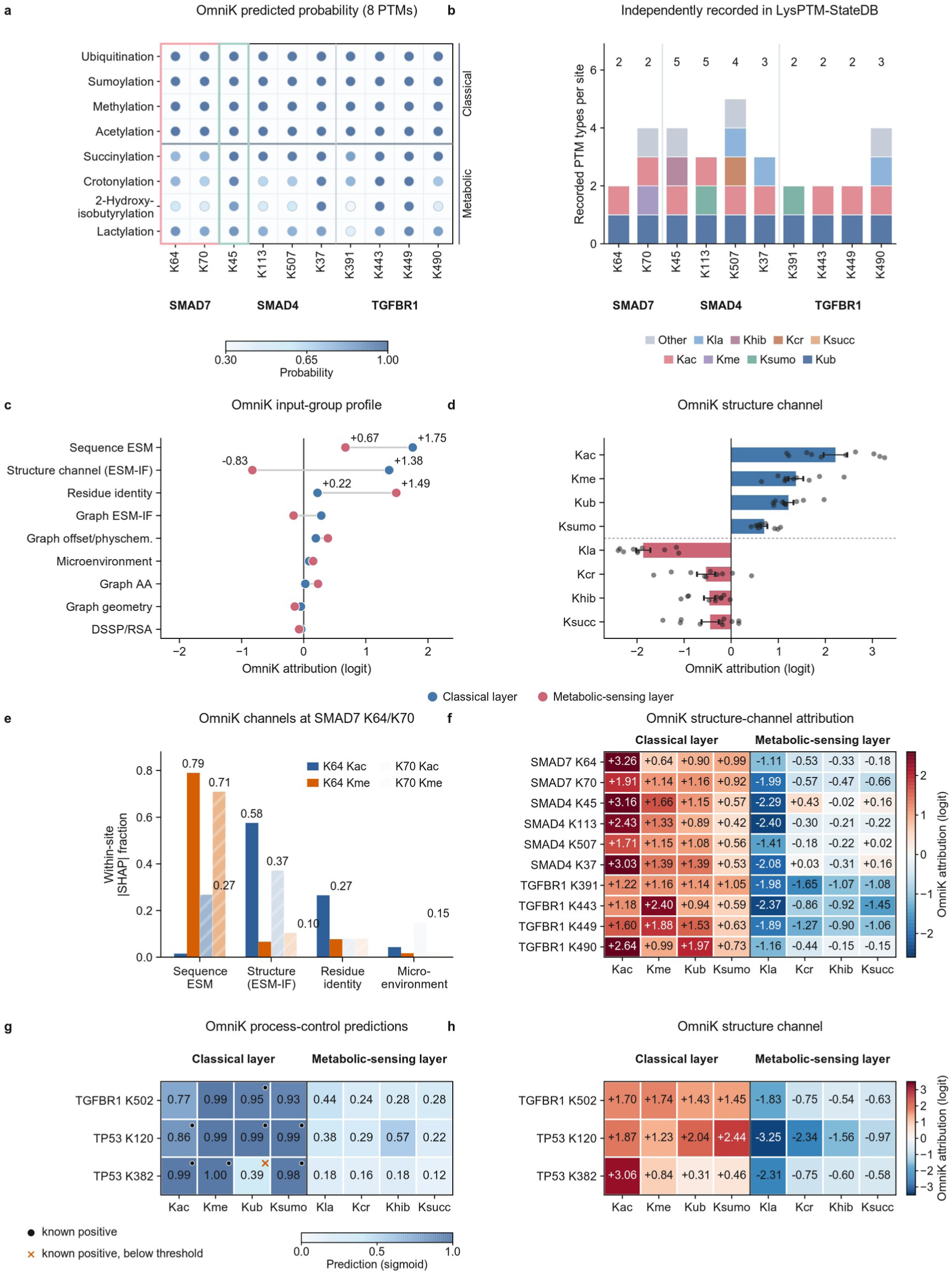
Model output and input dependency for TGF-β/Smad anchor sites. **a**, Historical predicted probabilities for 10 anchor sites across eight PTM categories, grouped into “canonical” (Kub/Ksumo/Kme/Kac) and “metabolic-sensing” (Ksucc/Kcr/Khib/Kla) layers. Boxes highlight Kac/Kme candidates for SMAD7 K64/K70 and Kac for SMAD4 K45. **b**, PTM composition for each anchor site; stack height represents the number of modification types (with “other” modifications—Kmal/Kgly—shown in gray), and the top of each bar indicates the number of source databases. **c**, Average signed Shapley values for nine input groups across the two task layers. **d**, Average Shapley values for the “dense structure ESM-IF” input group across eight tasks; points represent the 10 anchor sites, with error bars indicating the standard error of the mean. **e**, Absolute Shapley value contributions for Kac/Kme at SMAD7 K64/K70 across four major input groups, normalized by the sum of absolute contributions from all nine input groups for each site–task pair. **f**, Shapley values for the 10 anchor sites across eight tasks, based on the “dense structure ESM-IF” input. **g**, Predicted probabilities for three control sites (TGFBR1 K502, TP53 K120, and TP53 K382); black dots denote known positive sites, while orange crosses indicate known positive sites that fall below the task-specific threshold. **h**, Shapley values for the three control sites, based on the “dense structure ESM-IF” input.

Placing the sites into one prediction space separated the layers (Fig. 8a). Grouping the eight modifications into a classic regulatory layer (Kub, Ksumo, Kme, Kac) and a metabolic-sensing layer (Ksucc, Kcr, Khib, Kla), the classic layer was saturated (p10-p90 = 0.996-1.000) and the metabolic layer spanned 0.475-0.995. Structurally, SMAD7 K64/K70 lie in a low-confidence N-terminal region (pLDDT 34.0 and 33.8) at high predicted relative solvent accessibility (RSA 0.985 and 1.000), whereas SMAD4 K45 lies in a well-folded domain (pLDDT 95.4) at moderate exposure (RSA 0.834). All 10 sites are recorded in LysPTM-StateDB (Fig. 8b), SMAD4 K45 covering Kac, Kub, Khib and Kmal, SMAD4 K507 five classes and SMAD7 K70 four.

Whether the model draws on different input evidence for the two layers was tested by exact site-level Shapley decomposition for the 10 anchors across 8 PTM tasks and 9 input feature groups, all 512 coalitions enumerated per case, with a maximum additivity error of 5.33 × 10^-15^ over 13 cases by 8 tasks. Aggregated by layer (Fig. 8c), the classic layer depended on sequence ESM (+1.75) and dense-structure ESM-IF (+1.38), whereas the metabolic layer shifted to sequence ESM +0.67, dense-structure ESM-IF -0.83, residue identity +1.49 and graph offset/physicochemical +0.39. The dense-structure ESM-IF group was positive for classic tasks (Kac +2.22, Kme +1.37, Kub +1.22, Ksumo +0.70 logit) and negative for metabolic tasks (Kla -1.87, Kcr -0.53, Khib -0.46, Ksucc - 0.45), with all 10 Kac values positive (+1.18 to +3.26) and all 10 Kla values negative (-2.40 to -1.11). This layering gave testable leads for SMAD7 K64/K70 acetylation and K70 methylation (Fig. 8e). Both scored high in Kac and Kme, 0.991 and 0.999 for Kac against 0.855 and 1.000 for Kme, through different channels, Kac from dense-structure ESM-IF (0.58 and 0.37) and Kme from sequence ESM (0.79 and 0.71), the same pattern recurring at the other anchors (Fig. 8f), Kac at SMAD4 K45 on dense-structure ESM-IF (+3.16) and residue identity (+2.30) and at TGFBR1 K449/K490 at +1.60/+2.64, with the per-site heat map positive for Kac and negative for Kla at all 10 sites, so the layering is not driven by SMAD7 K64/K70 alone.

## Discussion

OmniK shows that integrating sequence and structural information in one framework improves the joint prediction of multiple lysine modifications. Under identical splits the structural configuration outperformed the sequence baseline and the complete model reached macro-AUROC 0.965, indicating that structural context beyond the local sequence adds information for site discrimination (Fig. 3a). Joint training benefited annotation-poor tasks most—lactylation and succinylation gained far more than ubiquitination and acetylation—consistent with a role for shared representations under limited supervision (Extended Data Table 1). Discriminative power held across all eight species with sufficient evaluable tasks, and strict species-level holdout showed that OmniK’s sequence, structural and shared representations partly bridge species label-distribution differences, easing the shortage of experimental annotation for new species (Fig. 3b,c). The value is that a lysine’s multiple modification potentials can be assessed through a common representation, giving a consistent basis for state comparison.

Organising evidence site by site moves comparison between modification types from independent lists to state analysis on a common coordinate system. DeepMVP/PTMAtlas has shown that systematically organised mass-spectrometry data can support multi-type PTM prediction^13^. LysPTM-StateDB further integrates our reanalysis with public resources, unifying records under traceable site keys and supporting comparison of state combinations, evidence coverage and functional associations (Fig. 4). This integration also exposes how observation opportunity shapes interpretation. More extensively measured proteins more readily accumulate modification records, so after observation-depth correction, oxidative-phosphorylation and ribosome associations were retained in both catalogues while the classic cancer-signalling pathways examined showed no robust positive enrichment (Fig. 5). Functional work is thus directed towards energy metabolism and protein synthesis, showing that the meaning of multiple modifications depends on modification composition as well as observation opportunity.

The perturbation-response atlas further shows that relationships between modification states must be understood in context. Where concurrent-comparison requirements were met, the direction of the Ksucc–Kac correlation changed with treatment or genotype background, suggesting that cross-modification association may be shaped jointly by enzymatic activity and the metabolic environment (Fig. 6a). Meanwhile, translation-machinery hubs enriched in some tissues did not show a higher proportion of strong responses, so proteins accumulating more records need not show larger perturbation amplitude (Fig. 6c,d). Catalogue multiplicity and response plasticity are therefore complementary—known state coverage versus response under changing conditions—and this link guides the choice of enzyme-perturbation, metabolic-intervention and time-series experiments.

Network and translational analyses connect this state information to proteins and modules worth prioritising. The translation-related signal in HCIN concentrates on edges whose both ends are max8, while different predicted-multiplicity tiers show distinct functional biases, indicating internal heterogeneity among higher-order candidates (Fig. 7). The max8 and Ksumo-positive states are collinear within this subset, so their contributions cannot yet be separated, but the stratification helps select functionally distinct candidates for validation. Depth-corrected ultra-high-order hubs remain enriched for approved-drug and structure-based-ligand labels, whereas evidence from clinical variation and survival analysis is limited, so multi-modification information currently suits candidate prioritisation for chemical intervention.

The TGF-β/Smad case shows how model interpretation can refine such experimental questions. With existing site studies as reference^4,5^, the distinct input dependencies that different modification tasks exhibit at the same site provide a basis for choosing neighbouring-residue substitutions and modification-enzyme perturbations (Fig. 8). Attribution, however, reflects model behaviour at a specific checkpoint and baseline and cannot directly establish enzyme-recognition mechanisms. More broadly, the model remains constrained by uneven species and task label coverage, mass-spectrometry detection bias and static inputs, and does not yet incorporate modification-enzyme expression, metabolite availability or stimulus timing. Catalogue multi-state, model joint evaluation and perturbation correlation correspond to different levels of evidence. Matched-sample parallel quantification of multiple modifications, site-occupancy measurement and functional intervention can test candidate relationships and supply supervision for condition-specific modelling.

The primary value of OmniK is establishing a common foundation for the prediction and analysis of lysine modification information scattered across tasks and resources. The model evaluates eight modification potentials at a site in a single inference, letting sparsely annotated modifications draw on shared representations and extending candidate screening to sites lacking complete experimental records. LysPTM-StateDB and the perturbation-response atlas further provide traceable observational evidence and contextual clues for comparing existing states around the same coordinate, identifying evidence gaps and selecting regulatory relationships worth validating. The framework thus moves lysine modification research from fragmented site identification to multi-state comparison and experimental prioritisation, offering a scalable toolkit and data foundation for dissecting modification-dependent protein function and designing targeted intervention experiments.

## Methods

### Searching and screening in public mass spectrometry projects

Candidate projects were retrieved from the PRIDE public proteomics database^16^ using search terms covering English aliases and common chemical prefixes for eight lysine modifications. Projects were included if they explicitly involved enrichment of lysine modifications, had resolvable species information, used antibody-based or chemical enrichment, and provided downloadable raw files. Eligible projects were grouped by modification type and PXD accession, yielding 142 modification–project combinations corresponding to 140 unique PXD accessions and 1,633 RAW files.

### Standardized reanalysis and site-level quality control

All projects were independently reanalysed using MaxQuant 2.7.5.0^17,18^, applying a standardized set of search parameters. These included Trypsin/P digestion, carbamidomethylation of cysteine as a fixed modification, oxidation of methionine, protein N-terminal acetylation and the target PTM as variable modifications, a minimum peptide length of 7 amino acids, a maximum peptide mass of 4,600 Da and a maximum of 5 modifications per peptide.

Precursor ion tolerances were set at 20 ppm for the first search and 4.5 ppm for the main search. Settings such as the number of allowed missed cleavages, minimum ratio count, match-between-runs, second peptides and label-free quantification were documented for each project in the mqpar.xml files and run logs (Supplementary Table S2).

A target–decoy approach controlled the false discovery rate (FDR) at 1% at the PSM/peptide, protein and site levels. Sites required a localization probability > 0.75, with an additional cutoff of FLR ≤ 0.01 where the false localization rate (FLR) was available in the results^32^. Following sequence verification, validation of the central lysine residue and deduplication, 162,278 high-confidence lysine modification sites were obtained. The 162,278 reanalysed sites represent the aggregate results across all species. Among positives in the supervision matrix, the proportion of human sites varied by task: approximately 63% for ubiquitination, 88% for SUMOylation, 54% for crotonylation, 36% for acetylation, 8% for 2-hydroxyisobutyrylation, 79% for lactylation, 15% for succinylation (with sites primarily sourced from the multi-species PLMD database) and 66% for methylation. Across the three splits, the numbers of positives were 316,769 for ubiquitination, 221,602 for acetylation, 88,967 for 2-hydroxyisobutyrylation, 60,522 for SUMOylation, 56,669 for crotonylation, 29,227 for succinylation, 21,007 for lactylation and 14,571 for methylation. The number of sites for 2-hydroxyisobutyrylation was close to the 88,687 sites in the reanalysis resource, with the species distribution dominated by non-human organisms such as wheat, rice, *Arabidopsis thaliana*, *Trypanosoma brucei* and *Toxoplasma gondii*. The number of labelled sites varies by more than an order of magnitude across tasks. Tasks with small sample sizes are reported separately as imbalanced tasks.

Three sources of uncertainty in the mass spectrometry analysis inform the interpretation of the site counts. First, each project was independently filtered at a 1% site-level FDR before merging and deduplication. The FDR for the combined catalogue is higher than that of any individual project because true sites frequently recur across projects and are collapsed into a single entry, whereas random false positives rarely recur and are largely retained. This inflation becomes more pronounced as the number of projects increases. The 1% site-level FDR reported here was calculated independently for each project. Second, some pairs of modifications have identical or nearly identical masses. Kme3 (+42.0469 Da) and Kac (+42.0106 Da) differ by 0.0363 Da, corresponding to approximately 18 ppm for a 2,000 Da peptide or 8 ppm for a 4,600 Da peptide. They are theoretically distinguishable at the precursor level, but in practice separation depends on instrument precision and the mass accuracy of fragment ions. Kla (+72.0211 Da) and carboxyethylation (CEL) are isomers with identical masses, as are Khib (+86.0368 Da) and 3-hydroxybutyrylation or 2-hydroxybutyrylation. These isomers cannot be distinguished by mass alone. Similarly, diGly remnants (K-ε-GG) can originate from ubiquitin, NEDD8 or ISG15. Given these ambiguities at the peptide level, sites were categorized using the modification definitions in the search software. Third, some projects used data-independent acquisition (DIA). We analysed these using MaxDIA with a spectral library (dia-lib), a workflow distinct from that for data-dependent acquisition (DDA).

### Site keys and multi-label annotation

All sites were represented by a standardized site key comprising the UniProt accession and 1-based lysine coordinate (site_id, written as UniProtAcc_Kpos). Supervision labels for the eight prediction tasks came from three sources: data reanalysed in this study (methylation, crotonylation, lactylation and 2-hydroxyisobutyrylation), the PTMAtlas dataset and associated positive and negative labels released with DeepMVP (ubiquitination, acetylation, methylation and SUMOylation)^13^, and PLMD^14^ and dbPTM^15^ (which, together with the reanalysed data, provided succinylation positives, with candidate negatives constructed for this study). Sites unobserved in all sources were labelled unknown and excluded from loss and metric calculations. The label matrix was recoded in multi-label format across the eight tasks. Site records were partitioned into protein-disjoint training, validation and test sets with 1,666,028, 210,344 and 209,846 sites and 105,682, 13,652 and 13,439 protein identifiers, respectively (Supplementary Tables S1 and S3).

Five-fold cross-validation was conducted entirely within the training set. The test set was excluded from partitioning, hyperparameter tuning, threshold selection and temperature calibration. The protein grouping for each fold, record counts and fixed test-set configuration are given in the Supplementary Methods.

Candidate negatives for the eight modification tasks, including crotonylation, 2-hydroxyisobutyrylation and lactylation, followed the core definition used in DeepMVP^13^. To construct candidate negatives in this study, we selected lysines in proteins with at least one high-confidence positive site for the target modification, excluding sites for which evidence of that modification existed in the reanalysis or in PTMAtlas, UniProtKB, PLMD, CPLM or dbPTM. Candidate negatives indicate a lack of experimental evidence for the modification and are distinct from sites confirmed as unmodified by mass spectrometry. During training, candidate negatives were sampled without replacement up to a prespecified task-specific limit, and class weights were used to address imbalance. For PTMAtlas-derived tasks (ubiquitination, SUMOylation and acetylation), we used the negative samples released with DeepMVP. For succinylation, we combined positives from this study and PLMD and used candidate negatives constructed in this study.

### Predicted tasks and observed modification classes

The eight prediction tasks differ from the seven observed modification categories shown in Fig. 2a because the resource and the prediction tasks have different criteria for inclusion. Five categories overlap: methylation, crotonylation, lactylation, 2-hydroxyisobutyrylation and succinylation. These were systematically observed in the project’s mass spectrometry data and had positive and negative examples to support supervised learning. Task selection followed two criteria. First, each modification had to have sufficient experimental positives and candidate negatives defined by the source or constructed by sampling to provide a reliable supervision signal. Second, publicly reproducible baseline methods and a common evaluation framework were required for performance comparisons. Malonylation and ADP-ribosylation, which are unique to Fig. 2a, had relatively few sites (2,456 and 2,914, respectively) and lacked directly comparable public benchmarks. They were retained as observed categories in the resource. Conversely, ubiquitination, SUMOylation and acetylation are included among the prediction tasks, with relevant PTM data available from DeepMVP/PTMAtlas^13^. Dedicated baselines included ESA-UbiSite^33^ and SUMOnet^34^. The sources and versions of other methods were checked against the original publications^13,33–38^, allowing direct comparisons with published approaches. The eight tasks thus cover modifications profiled in depth in this study as well as modifications with public benchmarks. The reanalysis observed seven categories, including malonylation and ADP-ribosylation. The eight prediction categories add ubiquitination, SUMOylation and acetylation and omit malonylation and ADP-ribosylation. The perturbation-response table expands the prediction categories to nine by including malonylation. Category mappings, counts and conversion rules across these three data layers are given in Supplementary Table S1.

### Sequence and structure clustering with MMseqs2 and Foldseek

To avoid homology leakage, we performed protein-level sequence and structure clustering before data partitioning and assigned the resulting components as indivisible units. We used MMseqs2 version 18.8cc5c with the easy-cluster command and parameters --min-seq-id 0.3 -c 0.8 --cov-mode 0 --threads 32. This required query and target coverage ≥ 80% and sequence identity ≥ 30%, yielding 46,736 sequence clusters. Each cluster was kept within one of the training, validation or test splits. For structure clustering, we used Foldseek version 10.941cd33 to calculate tm = max(qTM, tTM) for each query–target structure pair and established a homology edge when query ≠ target and tm ≥ 0.5. We chose max(qTM, tTM) over alntmscore because qTM and tTM are normalized by the full lengths of the query and target, respectively, which helps prevent erroneous merging based on high scores from local domains or partial alignments. The audited TM-score graph contained 3,466,049 unique query–target pairs.

We used union–find to merge members of each MMseqs2 sequence cluster and the endpoints of every TM edge with max(qTM, tTM) ≥ 0.5, yielding 13,559 indivisible components. These components were assigned to the training, validation and test sets in an 80/10/10 ratio by site count. The sets contained 105,682/1,666,028, 13,652/210,344 and 13,439/209,846 proteins/sites, respectively (132,773 proteins with structures and 2,086,218 site records in total). The leakage audit found no cross-split protein overlap, no cross-split sequence clusters (0/46,736) and no cross-split edges with TM ≥ 0.5 (0/3,466,049), including at TM ≥ 0.6 and ≥ 0.9. The highest TM scores were 0.4999 for test versus training, 0.4995 for test versus validation and 0.4999 for validation versus training. The splits therefore share no proteins, sequence clusters or detected edges with TM ≥ 0.5.

### Multi-species protein-level holdout evaluation

We constructed a multi-species dataset using the strict split, keeping the site records and protein-disjoint splits fixed. The training, validation and test sets contained 1,666,028, 210,344 and 209,846 sites (105,682, 13,652 and 13,439 proteins), respectively.

We used the thresholds and metrics defined in the main text. Metrics were calculated only on known labels (0/1), using the validation threshold for each PTM. Micro-F1 pools all known label entries in each group. Macro-F1 is averaged over PTMs with both positive and negative examples. AUROC and AUPRC are calculated for each PTM. This evaluation used the same inputs, model configuration and metric definitions as the main analysis. No species-specific threshold selection or temperature calibration was performed.

### Strict zero-shot species transfer evaluation

To evaluate the model’s ability to transfer to species unseen during training, we used a strict species-level holdout. Data from *Saccharomyces cerevisiae*, *Drosophila melanogaster*, *Arabidopsis thaliana*, *Escherichia coli*, *Aspergillus niger* and *Bacillus subtilis* were excluded entirely from both the training and validation sets. Sites with known labels from these species were combined into an independent test set. The model was retrained using only data from the remaining species and selected using their validation set. Data from the held-out species were excluded from training, model selection and threshold adjustment. We calculated F1, AUROC and average precision (AP) for each species–modification combination with both known positive and negative labels. Of the 48 possible combinations, 21 met this criterion, with coverage varying by species and modification.

### Multimodal feature extraction

Sequence inputs included a 73-residue window centred on the target lysine, the central 31 residues and the mean ESM-2 embedding across the full protein. Per-residue ESM-2 embeddings have 1,280 dimensions^19,20^. ESM-IF1 generates 512-dimensional residue embeddings from backbone coordinates^39^, which are used for dense structure windows, protein-level structure means and pocket graph nodes. Each pocket graph node has a 547-dimensional input comprising 34 cached residue descriptors, a 512-dimensional ESM-IF1 embedding and a one-dimensional embedding availability flag. Residue coordinates and edge indices are passed separately, and edge distances are encoded in 16 dimensions^21–25^. The site microenvironment is represented by six physicochemical descriptors. Precomputed features are stored in shards deduplicated by protein and aligned to sites and valid residues at load time (Supplementary Methods, section S5.1).

### Model architecture

OmniK uses two structure towers and learnable task attention. The sequence tower uses multi-scale convolution and a six-layer, eight-head Transformer^40^. The dense structure tower encodes per-residue ESM-IF1 embeddings and aligned residue and site features as structural tokens using a six-layer, eight-head Transformer. Sequence and dense structure tokens exchange information via eight-head bidirectional cross-attention. The pocket graph tower updates scalar and vector features through three layers of SE(3) geometric attention^41^ and aggregates them into a 547-dimensional graph representation. A softmax gate fuses sequence, dense structure and graph representations, conditioned on the microenvironment and structure availability. Local and protein-level sequence representations, the protein-level ESM-IF1 mean and the microenvironment are then incorporated into a shared projection. Learnable task attention extracts each task’s context from the sequence tokens before cross-attention. Task adapters, task-specific modules, a dynamic cosine classifier and a feature separator then produce eight sigmoid scores^42,43^ (Supplementary Methods, section S5).

### Training, evaluation and robustness

The two-structure-tower model used asymmetric focal loss (ASL) with label-state weights, homoscedastic task weighting and an auxiliary representation loss. The data loader distinguished positives, candidate negatives and unknowns. Training used supervised contrastive loss and replay of samples selected on the basis of uncertainty trajectories. The metrics in Fig. 3d were calculated using the original known 0/1 labels (Supplementary Methods, section S6).

The two-structure-tower model was trained from scratch for 50 epochs. Inputs were feature shards. Training used distributed data parallelism on two NVIDIA GeForce RTX 4090 GPUs, with a microbatch of 256 sites per GPU, four steps of gradient accumulation and a nominal global batch size of 2,048. The AdamW base learning rate was 3 × 10^-5^ and weight decay was 0.02. Cosine scheduling used 150 warm-up steps. Training used bfloat16 automatic mixed precision and a maximum gradient norm of 1.0.

The main evaluation reports AUROC, AUPRC, F1, MCC, precision and recall on an independent test set with no proteins shared with the training set. Task-specific metrics are shown in Fig. 3d and single-task comparisons in Extended Data Table 1. Cross-fold stability was assessed on the same fixed test set using five models from protein-disjoint folds within the training set (Extended Data Fig. 2 and Supplementary Fig. 5). Fold assignment used only training records, and the test set was excluded from partitioning, hyperparameter tuning, threshold selection and temperature calibration. To mitigate homology leakage, we used component-disjoint splits constructed from MMseqs2 sequence clusters (sequence identity ≥ 30%) and evaluated Foldseek structure edges (TM-score ≥ 0.5), as described under “Sequence and structure clustering with MMseqs2 and Foldseek”. Within this split, we reassessed discrimination by stratifying test sites by their maximum TM-score relative to the training set. Feature ablation (F series) compared macro- and micro-averaged metrics under the same split (Supplementary Table 15).

### Evaluation of co-modification predictions

OmniK outputs eight probabilities in parallel for the same residue. The product of the predicted probabilities of any two modification heads (A and B), p_A_ ×p_B_, was used as a joint score for the two modification states at that site. On the independent test set, we calculated the AUC for each PTM pair using the evaluable set of sites for that pair, with the joint catalogue record as the label and the score as the continuous discriminator (Fig. 3h). We then binarized the score at the threshold and compared it with the joint catalogue record (Fig. 3g), measuring agreement with Cohen’s κ and MCC (Fig. 3i)^44^. This evaluation quantifies the model’s ability to distinguish joint state labels at individual sites for 10 PTM pairs. It does not estimate the probability of joint occurrence, simultaneous occupancy on the same molecule or causal crosstalk.

### Database comparison and snapshots

LysPTM-StateDB inputs included the project-level reanalysis results and publicly available standardized site snapshots (PTMAtlas, PLMD and dbPTM)^13–15,45^. All sources were harmonized to accessions, 1-based coordinates and a controlled PTM vocabulary, and the source information supporting each state was retained after site-level deduplication^13–15,45^. Comparisons were performed at the site level (exact accession and coordinate) and protein level (exact accession). We distinguished single-PTM sets, comprising all sites for each modification, from multi-PTM-state sets, comprising sites with at least two PTMs recorded in the catalogue. The human subset was identified by taxonomy ID 9606 (Fig. 4, Extended Data Fig. 3 and Supplementary Figs. 6–8). StateDB mass spectrometry evidence includes the 140 PXD projects reanalysed in this study and the standardized public site snapshots, with each source labelled in the catalogue. The reanalysed sites share the mass spectrometry workflow and inclusion criteria used for training, validation and test sites. We therefore excluded all proteins and sites previously used for training, validation or testing when defining the independent StateDB evaluation set.

### Cross-task classification in the independent state set

To characterize model decisions on the independent state set, we used probabilities from all eight OmniK output heads to construct an 8 × 8 cross-task classification matrix. Each column represents sites known to carry one modification, and each row represents positive model calls for a modification. For each cell, the denominator comprises sites in the column set that also have the row modification recorded. Diagonal entries are therefore the positive-call rates for each task on its own reference set (Fig. 4g). A second matrix shows the positive-call counts as log₁₀(count + 1) (Fig. 4h). Rates account for differences in the sizes of the co-modification reference sets, while counts retain absolute magnitudes. The matrix characterizes model decisions conditional on the reference sets and reflects dependencies in the shared representation. It does not estimate the prevalence of co-modification in the catalogue.

### Functional enrichment and adjustment for observation depth

We used proteins as the statistical unit for functional enrichment, aggregating repeated sites within each state by protein. Fold enrichment of each state’s protein set in predefined functional modules was log₂-transformed for display (Fig. 5a, Extended Data Fig. 4 and Supplementary Figs. 9–13). To address confounding by observation depth, whereby proteins with more observations are more likely to be classified as multiply modified, we ranked genes by the number of observed lysine sites and matched groups within equal-count strata. Enrichment was calculated within strata, and the common effect was pooled using the Mantel–Haenszel method (fold_adj)^27^. We controlled the FDR across tests using the Benjamini–Hochberg procedure^26^ (Fig. 5b, d-f and Extended Data Fig. 5). Pathway enrichment used KEGG human pathway annotations^46^. The snapshots, filters and backgrounds for each panel are given in Supplementary Methods, section S9.4.

### Perturbation-response data cleaning and direction labelling

We integrated perturbation data from 131 independent sources. After standardized statistical comparisons, direction labelling and site-key mapping, the main table comprised 2,363,865 site-level observations across 36 columns, covering 120 projects, 568 comparisons, 20,186 proteins and 22 tissue systems. Each record was labelled UP or DOWN according to the sign of the log₂ fold change (log₂FC) in the treatment group relative to the control group. Statistical significance was recorded separately. Of the 2,348,177 records with finite effect sizes, 2,008,306 (85.5%) mapped to LysPTM-StateDB site keys using accession and 1-based coordinates (Extended Data Fig. 6a). Counts are based on response records, so the same modified site can be counted across multiple projects and treatments.

### Perturbation coupling and tissue plasticity

Within-experiment coupling was calculated only for units sharing a project, comparison and set of sites, with at least 20 shared sites. Coupling direction was measured by within-experiment Spearman ρ, and FDR < 0.05 was indicated (Fig. 6a). For cross-project tissue-level coupling, we aggregated sites by tissue and calculated Spearman ρ for each PTM pair × tissue unit. We used Cochran’s Q test for heterogeneity and an ordinary least squares (OLS) interaction F test to assess tissue dependence of the coupling slope. We also report comparisons without significant slope interactions (Fig. 6b and Extended Data Fig. 6c, d). We assessed tissue plasticity in two ways. For multi-modification hub density, we compared the proportion of multi-modification hub sites between the translational machinery gene set and background genes in 12 evaluable tissues. The common odds ratio (OR) was estimated using Mantel–Haenszel pooling after matching in equal-count rank strata. For perturbation-response magnitude, we compared the proportions of strong-response units (|log₂FC| ≥ 1, after depth adjustment) between the two gene sets in 17 tissues (Fig. 6c, d). Extended Data Fig. 6 shows sensitivity to different counting definitions, Fisher z confidence intervals and the breakdown by modification^47,48^.

### Clinical variant associations with TCGA and ClinVar

We mapped LysPTM-StateDB site keys to TCGA pan-cancer somatic mutation records using gene symbols and 1-based protein coordinates^49^. The reference residue had to be wild-type lysine, and the number of lysine residues in each protein provided the denominator of available sites for site-level enrichment tests. For each cohort × endpoint × PTM state × catalogue scope combination, we fitted a Cox proportional hazards model and performed a log-rank test. We used Benjamini–Hochberg FDR correction and flagged combinations with insufficient events as underpowered. We assessed four candidate cases against four criteria: paired evidence within the same cohort, variant functional annotation, evidence of site-level PTM function and validation in an independent cohort. For germline variant associations, we annotated hub genes using a ClinVar gene-level summary snapshot (28 September 2026)^50^. We tested three binary endpoints: presence of a ClinVar record, presence of a reported pathogenic or likely pathogenic variant allele and designation as a Mendelian disease gene (MIM). Genes were ranked by the number of observed sites and partitioned into equal-count strata. Common ORs were estimated using the Mantel–Haenszel method.

### Small-molecule druggability enrichment

We obtained hub gene druggability annotations from the Open Targets Platform GraphQL v4 interface and the Pharos GraphQL interface^29,30^. Open Targets provided druggability categories (including approved drugs, clinical-stage drugs and structurally tractable ligands), drug and clinical candidate counts and gene essentiality. Pharos provided target development levels (TDL; Tclin, Tchem, Tbio and Tdark). Gene symbols were resolved to Ensembl gene identifiers (11,181 of 11,648 successfully resolved); Pharos matched 11,106 of 11,648. We treated each druggability endpoint as binary: any druggability annotation, approved drug, clinical stage, structurally tractable ligand, Tclin or Tchem, and Tclin. We compared ultra-high-order hubs (T4) with the remaining hubs (T1-T3) after stratifying genes into two equal-count groups by the number of observed sites per gene. Common ORs were estimated using the Mantel-Haenszel method. We used the Cochran-Armitage trend test to assess monotonic associations between modification order and druggability^51^, controlled the FDR using Benjamini–Hochberg correction and calculated the variance of stratified Mantel–Haenszel ORs using the Robins–Breslow–Greenland estimator^52^.

### Statistical analysis and visualization

We report effect sizes and uncertainty for all between-group comparisons. Coupling strength is reported as Spearman ρ with 95% confidence intervals (CIs) based on the Fisher z transformation^48^. We tested heterogeneity using Cochran’s Q^47^ and interactions using an OLS interaction F test. Binary classification metrics included AUROC, AUPRC, F1 and MCC. Agreement was assessed using Cohen’s κ and MCC^44^. Multiple testing was controlled using Benjamini–Hochberg FDR correction^26^. Statistical analysis and plotting used Python 3.10 with scikit-learn 1.7, NumPy 2.2, pandas 2.3, SciPy 1.15 and Matplotlib 3.8. PCA used the randomized SVD solver. t-SNE used the Barnes–Hut approximation in scikit-learn, with perplexity ≤ 30 and PCA initialization. Analyses used a fixed random seed (42). The seed, software versions and full commands accompany the code.

### Perturbation co-response interaction network

Candidate pair construction and stringent filtering. Protein pairs co-occurring in the same perturbation comparison formed the candidate pool. For each pair, we counted comparison records and independent PXD projects. The main analysis required ≥ 5 comparison records, ≥ 3 independent PXD projects and an LNGCN ensemble score ≥ 0.85. LNGCN is a distance-aware continuous-time graph model. We used its pretrained weights and ensemble mean scores based on ESM-2, ESM-IF1, DSSP and RSA features^28^, without retraining on the current dataset. HCIN was constructed using NetworkX.

External validation and evidence stratification. We used STRING v12.0^53^ with combined-score cutoffs of ≥ 400, ≥ 700 and ≥ 900. ENSP identifiers were mapped to UniProt, prioritizing matches in the candidate protein set to avoid losing synonym or isoform mappings. We used human physical interactions from BioGRID 5.0.263^54^, exact UniProt pair queries against IntAct^55^ using PSICQUIC and PubMed title/abstract searches for gene symbol co-mentions restricted by interaction terms. The 136 candidates not recovered by STRING at a score cutoff of 400 were classified as known, translation-associated, literature-supported or high-priority based on external database evidence, translation-core membership, shared Reactome pathways and PubMed co-mentions. High-priority candidates with a STRING score of 0 were designated P1, and those with scores of 150–399 were designated P2.

T4 and translation enrichment. T4 was defined according to the StateDB T4_ultra_high_order category, in which the highest-order site within a protein carries at least six modification types. Translation-core was defined using a list of 244 translational machinery genes. Using all non-HCIN candidate pairs as the background, we calculated the proportions of T4/T4, any-T4, translation/translation and any-translation HCIN edges, applied Fisher’s exact test and computed fold enrichment. We also stratified pairs by deciles of their maximum node degree and calculated observed-to-expected ratios and empirical P values from 5,000 stratified permutations. We repeated the analysis using highly co-occurring pairs (≥ 5 comparison records) outside HCIN as the background.

### Predicted multiplicity and ultra-high-order hub signals

A prediction was called high confidence when its score reached max(0.9, the frozen validation threshold for that task). The number of qualifying PTM categories for a lysine was denoted n_high_consensus. Eligible proteins were gene symbol representatives with predicted_K ≥ 10 and coverage_fraction ≥ 0.9. We assigned proteins to max 6, max 7 and max 8 groups by their highest n_high_consensus, with max 3-5 and max 0-2 as reference groups. Functional enrichment used proteins as the statistical unit, with the annotated eligible representatives from each annotation resource as the background. We used one-sided hypergeometric over-representation analysis (ORA) and a one-sided normal-score test with cross-stratification by predicted_K, sequence_length, median_site_plddt and train/val/test/unseen_protein. Benjamini–Hochberg correction was applied across all GO and Reactome terms within each contrast. Robust terms required q_ORA < 0.05, q_stratified < 0.05, fold enrichment ≥ 1.5, at least five hits and a stratified expectation of at least five. We stratified HCIN edges by the predicted maximum multiplicity groups of both endpoints and used Fisher’s exact test to assess T4/T4 and translation-core proportions. We stratified all 11,648 hub genes by predicted maximum multiplicity and used Fisher’s exact test to compare the druggability endpoints of T4 against T1–T3. This sensitivity analysis did not repeat observation-depth matching. Predicted multiplicity is distinct from modification occupancy and from experimentally observed StateDB T4 status.

### Site-level feature attribution

Feature group attribution used exact Shapley decomposition. For each case, we treated the nine input groups (sequence_ESM, sequence_residue_identity, structure_ESMIF, microenvironment_6D, graph_AA_onehot, graph_DSSP_RSA, graph_offset_physchem, graph_ESMIF and graph_geometry) as players in a cooperative game. We enumerated all 2^9^ = 512 coalitions. Using zero-valued inputs as the group baseline, we evaluated the marginal contributions of nonzero groups by forward passes to obtain group-level Shapley values in logit units. For each case × task, the completeness residual was the difference between the sum of the group Shapley values and the difference between the observed and baseline logits. Across 13 cases × eight tasks, the maximum absolute residual was 5.33 × 10^-15^, within floating-point tolerance. Here SHAP denotes exact attribution for the nine declared input groups. It does not resolve individual channels of the 1,280-dimensional ESM or 512-dimensional structural ESM-IF embeddings. Positional encodings and graph topology indices were held fixed. Zero-valued groups serve only as a computational baseline and do not represent a natural biological counterfactual. Attribution and the comparison in Fig. 8g used a fixed checkpoint with the dense structure tower and learnable task attention enabled.

Integrated gradients (IG) used 1% of the input as a mask-preserving baseline. Other inputs were held fixed, and we computed the integral along the straight path from baseline to input using 32-point Gauss–Legendre quadrature. Attribution was performed in feature space and does not estimate amino acid substitution effects. The completeness residual was the difference between the sum of feature attributions and the input–baseline logit difference. The maximum absolute residual across 13 cases × eight tasks was 8.64 × 10⁻^3^ logit units, and all residuals fell within the prespecified tolerance.

## Acknowledgements

Y. Chi, Q.T. Qian, R. Fu, and Y. Qu are members of the SHENG AI Hub (AI for Life-Course Epidemiology of Stress, Infection, and Healthy Aging). Y. Chi, J.H. Peng, Y.B. Fang, M.X. Li, Y.M. Xiao, and Y. Qu are members of the CLRA Hub (Cross Lung Research Alliance). Q.T. Qian, J.H. Peng, J.J. Zhao, Y. Qu, R. Fu, J.L. Liu, Y.M. Xiao, and Y. Chi are members of the Center for Biomedical System & Informatics. We acknowledge the support of the SHENG AI Hub, the CLRA Hub, and the Center for Biomedical System & Informatics.

## Author contributions

Y.C. and Y.K. conceived and supervised the study, provided overall project management and quality control, and critically revised the manuscript. J.P. developed the OmniK framework, performed model training and built the database. Y.F., M.L. and Y.X. contributed to the acquisition and construction of training data, the construction of LysPTM-StateDB and the perturbation-response dataset, and the development of the multifunctional platform. Q.Q., Z.W., Y.Q., J.L., R.F. and J.Z. performed data cleaning, data analysis and figure preparation. J.P., Y.F., M.L. and Y.X. wrote and revised the manuscript. All authors read and approved the manuscript.

## Data and code availability

The OmniK benchmark training, validation, and test sets, along with LysPTM-StateDB, perturbation data, pre-trained weights, and predictions for the entire human proteome, are available via Zenodo V1.0 (https://doi.org/10.5281/zenodo.24533479). The benchmark data are provided as separate training, validation, and test sets, while the human proteome predictions are organized according to four probability thresholds: 0.5, 0.6, 0.7, and 0.8. For each threshold, the corresponding files include sites where the predicted probability for at least three types of lysine modifications meets or exceeds that threshold. To facilitate access to LysPTM-StateDB and the perturbation data, we have developed a public web-based atlas (https://slightlyhug.github.io/LysPTM-StateDB/), which allows users to search for records—by protein, PTM type, research project, or experimental condition—view source annotations, and export filtered results. This atlas presents the data from Zenodo V1.0, preserving the original records and fields. **Code Availability.** The source code for OmniK and instructions for reproduction are available in the GitHub repository (https://github.com/Slightlyhug/OmniK), while the source code for the web-based atlas can be found in the LysPTM-StateDB repository (https://github.com/Slightlyhug/LysPTM-StateDB). Pre-trained weights can be obtained from the aforementioned Zenodo record. The datasets and pre-trained weights are licensed under CC BY 4.0, while the source code for OmniK and the web-based atlas is licensed under the MIT License.

## Extended Data

**Extended Data Table 1.** Comparison of single-task models and the OmniK graph-structure configuration on the independent test set.

| **Modification** |  | **Test sites (n)** |  | **AUROC** |  |  | **AUPRC** |  |  | **F1** |  |  | **MCC** |  |  |
| **Name** | **Abbrev.** | **Positive sites** | **Negative sites** | **Single-task** | **OmniK** | **Δ (OmniK − single-task)** | **Single-task** | **OmniK** | **Δ (OmniK − single-task)** | **Single-task** | **OmniK** | **Δ (OmniK − single-task)** | **Single-task** | **OmniK** | **Δ (OmniK − single-task)** |
|---|---|---|---|---|---|---|---|---|---|---|---|---|---|---|---|
| Ubiquitination | Kub | 28,835 | 60,458 | 0.9321 | 0.9317 | −0.0004 | 0.8994 | 0.9059 | +0.0065 | 0.8054 | 0.8106 | +0.0052 | 0.7144 | 0.7282 | +0.0137 |
| SUMOylation | Ksumo | 8,997 | 22,493 | 0.9475 | 0.9677 | +0.0203 | 0.9072 | 0.9534 | +0.0462 | 0.8179 | 0.8942 | +0.0762 | 0.7462 | 0.8567 | +0.1105 |
| Succinylation | Ksucc | 1,503 | 3,708 | 0.9070 | 0.9863 | +0.0793 | 0.8179 | 0.9779 | +0.1600 | 0.7402 | 0.9294 | +0.1891 | 0.6301 | 0.9023 | +0.2722 |
| Methylation | Kme | 1,572 | 3,225 | 0.8515 | 0.9247 | +0.0732 | 0.7953 | 0.8729 | +0.0776 | 0.6890 | 0.8029 | +0.1138 | 0.5541 | 0.7207 | +0.1666 |
| Crotonylation | Kcr | 4,608 | 11,294 | 0.9420 | 0.9728 | +0.0309 | 0.8911 | 0.9554 | +0.0643 | 0.8110 | 0.9001 | +0.0891 | 0.7350 | 0.8615 | +0.1265 |
| Acetylation | Kac | 19,841 | 47,912 | 0.9629 | 0.9673 | +0.0044 | 0.9436 | 0.9519 | +0.0083 | 0.8755 | 0.8876 | +0.0122 | 0.8281 | 0.8443 | +0.0162 |
| 2-Hydroxyisobutyrylation | Khib | 7,034 | 17,239 | 0.9741 | 0.9892 | +0.0150 | 0.9534 | 0.9838 | +0.0304 | 0.8996 | 0.9454 | +0.0457 | 0.8612 | 0.9246 | +0.0634 |
| Lactylation | Kla | 2,241 | 5,412 | 0.8852 | 0.9791 | +0.0939 | 0.7855 | 0.9707 | +0.1852 | 0.7102 | 0.9262 | +0.2161 | 0.5898 | 0.8991 | +0.3094 |
| Macro-average (eight classes) | — | — | — | 0.9253 | 0.9649 | +0.0396 | 0.8742 | 0.9465 | +0.0723 | 0.7936 | 0.8870 | +0.0934 | 0.7074 | 0.8422 | +0.1348 |

Δ denotes the change from the single-task model to OmniK (OmniK − single-task), obtained by subtracting unrounded metric values and reported to four decimal places. Positive values indicate an improvement over the single-task baseline.
Test sites (n). Positive sites (modified lysines) were curated from mass-spectrometry reanalysis and public resources. Negative sites (unmodified lysines) were constructed from source datasets or project-defined rules and do not represent mass-spectrometry evidence of non-modification.
Single-task, a dedicated model trained on a single lysine PTM class with the dense-structure tower enabled. OmniK, the joint multi-task graph-structure configuration. Both used the same feature stores, the same protein-level disjoint splits (held out by both sequence and structure) and the same species-rebalanced test set, and were trained for 50 epochs.
Macro-average (eight classes), unweighted mean across the eight modification classes.
AUROC, area under the receiver operating characteristic curve; AUPRC, area under the precision–recall curve; F1, F1 score; MCC, Matthews correlation coefficient.
Abbreviations of lysine PTM classes: Kac, acetylation; Kcr, crotonylation; Khib, 2-hydroxyisobutyrylation; Kla, lactylation; Kme, methylation; Ksucc, succinylation; Ksumo, SUMOylation; Kub, ubiquitination.

**Extended Data Table 2.** Zero-shot cross-species generalisation of OmniK on six species held out from supervised training and validation. Held-out species, Saccharomyces cerevisiae, Drosophila melanogaster, Arabidopsis thaliana, Escherichia coli, Aspergillus niger and Bacillus subtilis. Thresholds were set on the validation species. Scores are on a scale of 0 to 1.

| **Held-out species** | **PTM** | **Proteins (n)** | **Positive sites (n)** | **Negative sites (n)** | **F1** | **AUROC** | **AUPRC (AP)** | **Note** |  |
|---|---|---|---|---|---|---|---|---|---|
| Saccharomyces cerevisiae | Kub | 2,427 | 13,747 | 23,910 | 0.6934 | 0.8482 | 0.8170 |  |  |
| Saccharomyces cerevisiae | Ksumo | 1,932 | 1,998 | 4,996 | 0.7438 | 0.9013 | 0.8457 |  |  |
| Saccharomyces cerevisiae | Ksucc | 514 | 1,341 | 3,353 | 0.9129 | 0.9852 | 0.9742 |  |  |
| Saccharomyces cerevisiae | Kme | 167 | 125 | 313 | 0.8821 | 0.9806 | 0.9672 |  |  |
| Saccharomyces cerevisiae | Kac | 2,437 | 8,087 | 20,219 | 0.8597 | 0.9714 | 0.9524 |  |  |
| Drosophila melanogaster | Kub | 3,369 | 6,448 | 16,120 | 0.8510 | 0.9656 | 0.9368 |  |  |
| Drosophila melanogaster | Ksumo | 65 | 22 | 55 | 0.8372 | 0.8963 | 0.8835 | † |  |
| Drosophila melanogaster | Ksucc | 24 | 14 | 35 | 1.0000 | 1.0000 | 1.0000 | † |  |
| Drosophila melanogaster | Kme | 58 | 23 | 58 | 1.0000 | 1.0000 | 1.0000 | † |  |
| Drosophila melanogaster | Kac | 2,647 | 2,114 | 5,286 | 0.9617 | 0.9919 | 0.9881 |  |  |
| Arabidopsis thaliana | Kub | 3,236 | 3,047 | 7,619 | 0.8136 | 0.9391 | 0.9104 |  |  |
| Arabidopsis thaliana | Ksumo | 102 | 33 | 83 | 0.7586 | 0.9126 | 0.8532 |  |  |
| Arabidopsis thaliana | Kme | 627 | 342 | 856 | 0.9394 | 0.9936 | 0.9878 |  |  |
| Arabidopsis thaliana | Kac | 922 | 357 | 893 | 0.8882 | 0.9512 | 0.9382 |  |  |
| Arabidopsis thaliana | Khib | 3,606 | 11,102 | 27,756 | 0.9226 | 0.9865 | 0.9778 |  |  |
| Escherichia coli | Ksucc | 1,992 | 4,178 | 10,395 | 0.9135 | 0.9823 | 0.9700 |  |  |
| Escherichia coli | Kme | 32 | 10 | 26 | 0.9474 | 0.9962 | 0.9909 | † |  |
| Escherichia coli | Kcr | 310 | 1,454 | 1,939 | 0.8956 | 0.9644 | 0.9625 |  |  |
| Escherichia coli | Kac | 2,051 | 9,667 | 9,108 | 0.8911 | 0.9593 | 0.9682 |  |  |
| Aspergillus niger | Khib | 1,618 | 7,054 | 15,228 | 0.9069 | 0.9893 | 0.9840 |  |  |
| Bacillus subtilis | Kac | 1,419 | 5,507 | 6,644 | 0.9282 | 0.9794 | 0.9812 |  |  |
| **PTM** | **Species (n)** | **Proteins (n)** | **Positive sites (n)** | **Negative sites (n)** | **F1** | **Precision** | **Recall** | **AUROC** | **AUPRC (AP)** |
| Kub | 3 | 9,032 | 23,242 | 47,649 | 0.7558 | 0.8206 | 0.7006 | 0.9000 | 0.8638 |
| Ksumo | 3 | 2,099 | 2,053 | 5,134 | 0.7452 | 0.8483 | 0.6644 | 0.9012 | 0.8458 |
| Ksucc | 3 | 2,530 | 5,533 | 13,783 | 0.9135 | 0.9313 | 0.8964 | 0.9830 | 0.9710 |
| Kme | 4 | 884 | 500 | 1,253 | 0.9287 | 0.9758 | 0.8860 | 0.9908 | 0.9834 |
| Kcr | 1 | 310 | 1,454 | 1,939 | 0.8956 | 0.9258 | 0.8673 | 0.9644 | 0.9625 |
| Kac | 5 | 9,476 | 25,732 | 42,150 | 0.8942 | 0.8939 | 0.8946 | 0.9696 | 0.9645 |
| Khib | 2 | 5,224 | 18,156 | 42,984 | 0.9163 | 0.8914 | 0.9427 | 0.9869 | 0.9792 |
| **Test subset** | **PTMs (n)** | **Labeled sites (n)** | **Labeled proteins (n)** | **Known site-PTM pairs (n)** | **Micro-F1** | **Macro-F1** | **Macro-AUROC** | **Macro-AUPRC (AP)** |  |
| Held-out species | 7 | 171,023 | 15,118 | 231,562 | 0.8580 | 0.8642 | 0.9566 | 0.9386 |  |
| Remaining test set | 7 | 133,432 | 11,754 | 218,429 | 0.8469 | 0.8703 | 0.9589 | 0.9398 |  |

Only species–PTM combinations with known positive and negative labels are shown (21 of 48). Proteins (n) counts distinct proteins with at least one known label for the indicated PTM. Sites are lysine positions. † Small support, fewer than 30 positive or negative sites, or fewer than 100 known sites. Small-support combinations are retained, including perfect scores. Each row uses its own label denominator. The remaining 27 combinations are unavailable, not zero-performing.
Each PTM is pooled across its labelled held-out species, and species coverage differs by task. Proteins can overlap across PTMs, and site counts must not be summed to obtain unique sites. Kcr labels are available only in held-out E. coli. Kla has no known held-out labels and is excluded. Macro-F1 = 0.8642, macro-AUROC = 0.9566 and macro-AP = 0.9386 over the seven evaluable PTMs. Pooled micro-F1 over known site–PTM pairs = 0.8580.
Both subsets use Kub, Ksumo, Ksucc, Kme, Kcr, Kac and Khib. Labelled sites and proteins have at least one known label among those seven tasks. Macro metrics weight PTMs equally, and micro-F1 pools known site–PTM pairs. The remaining test set includes unresolved species and is not a certified seen-species control. Differences are descriptive, not a matched-domain or statistical-significance comparison.

**Extended Data Fig. 1.**
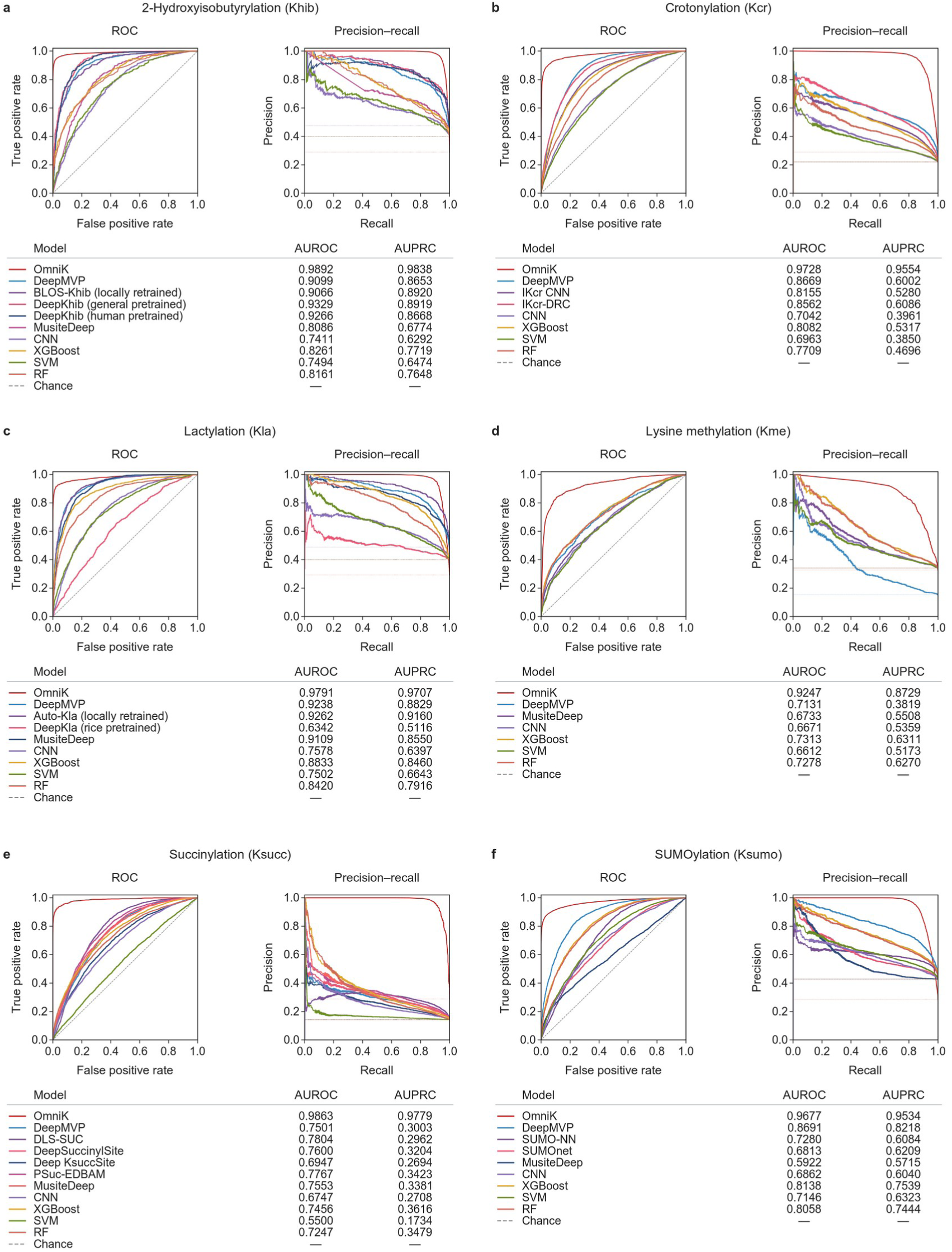
Comparison of methods for the remaining six modification types. **a–f**, 2-Hydroxyisobutyrylation, crotonylation, lactylation, methylation, succinylation and SUMOylation, respectively. Each panel shows ROC curves on the left and PR curves on the right. The table below each panel lists the AUROC and AUPRC for each method. Baselines include DeepMVP, general-purpose machine learning or deep learning methods, and specialized models. All models shown were retrained locally. See Fig. 3e, f for the acetylation and ubiquitination comparisons.

**Extended Data Fig. 2.**
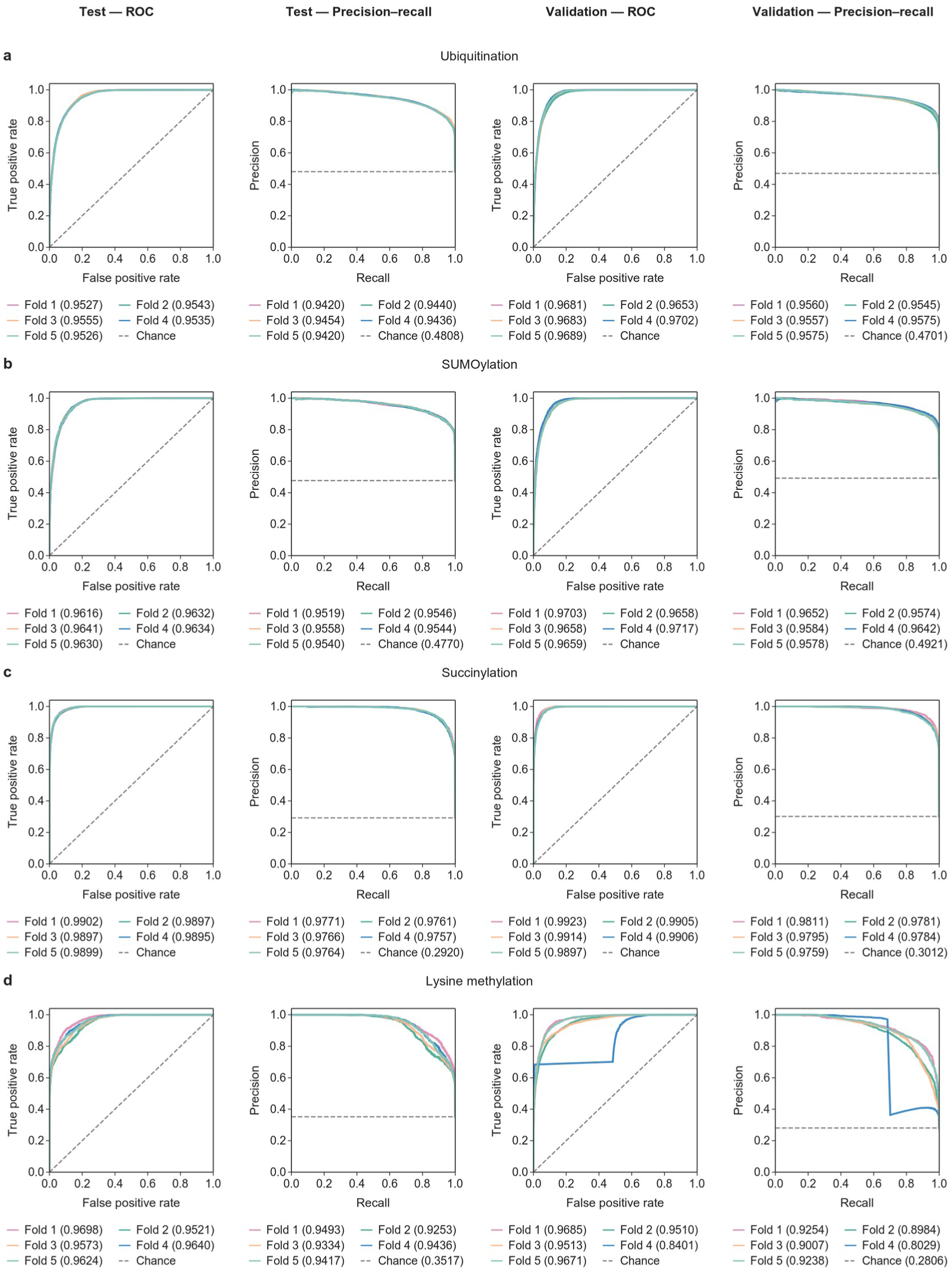
Per-task test and validation curves for the five training folds (first four tasks). **a–d**, Ubiquitination, SUMOylation, succinylation and methylation, respectively. From left to right, each row shows test ROC, test PR, validation ROC and validation PR curves for the five fold-specific models. Values in parentheses in the legends indicate the corresponding AUROC or AUPRC. Folds were protein-disjoint within the training set. All five models were evaluated on the same fixed test set, which was excluded from hyperparameter tuning, threshold selection and temperature calibration. The ROC chance line is the diagonal and the PR chance line is the proportion of positives in the evaluation set.

**Extended Data Fig. 3.**
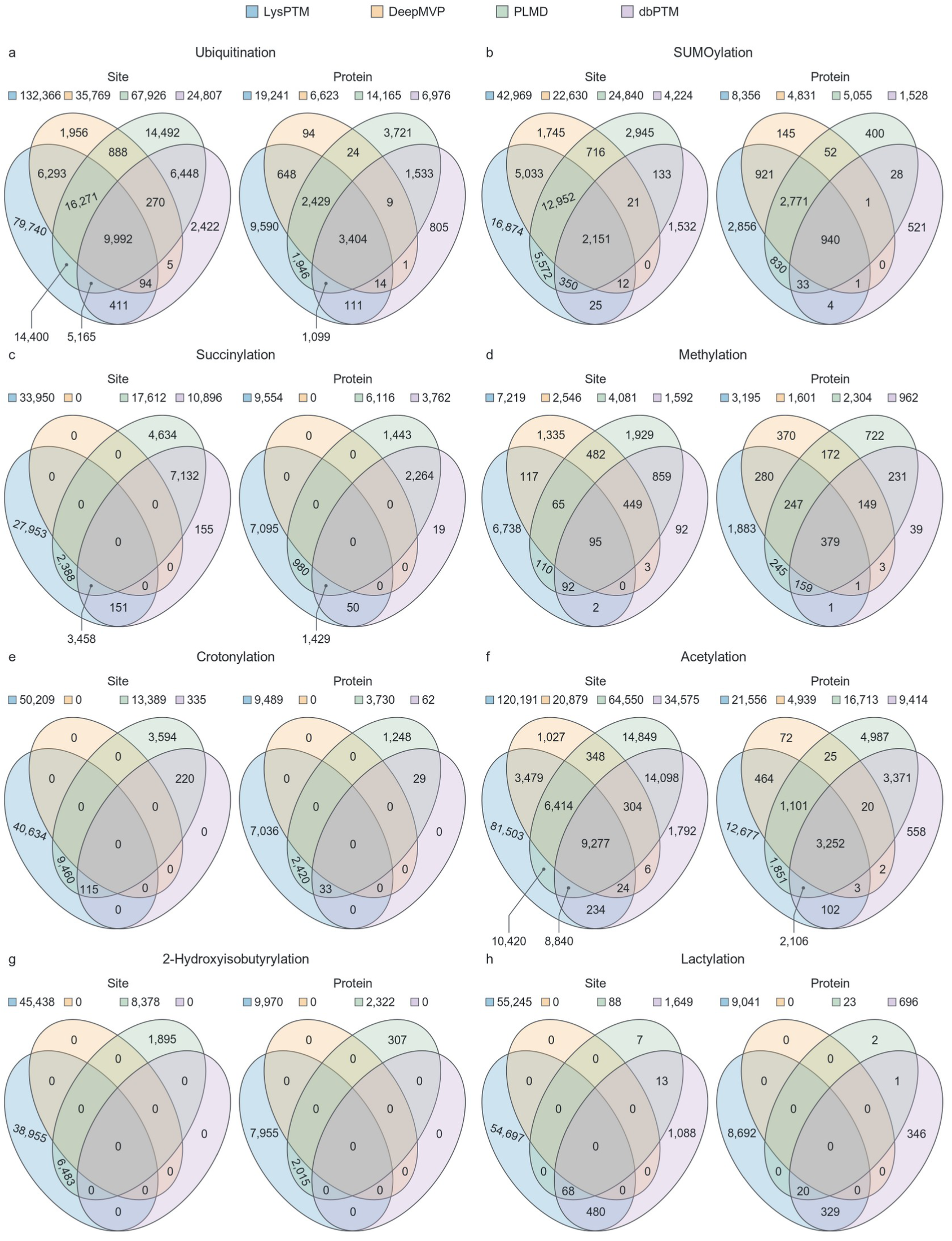
Site and protein coverage of multi-state lysine modifications across all species. **a–h**, Ubiquitination, SUMOylation, succinylation, methylation, crotonylation, acetylation, 2-hydroxyisobutyrylation and lactylation, respectively. The comparison is restricted to the multi-state subset, in which a site has at least two recorded PTM types within a database. The left plot in each panel counts unique sites by accession and 1-based coordinate, and the right plot counts unique proteins by accession. Comparisons include LysPTM-StateDB, PTMAtlas released with DeepMVP, PLMD and dbPTM. Numbers next to each database indicate set size and numbers inside the ellipses indicate counts for mutually exclusive membership regions. Ellipse areas are not scaled to set size. A site can appear in more than one modification panel.

**Extended Data Fig. 4.**
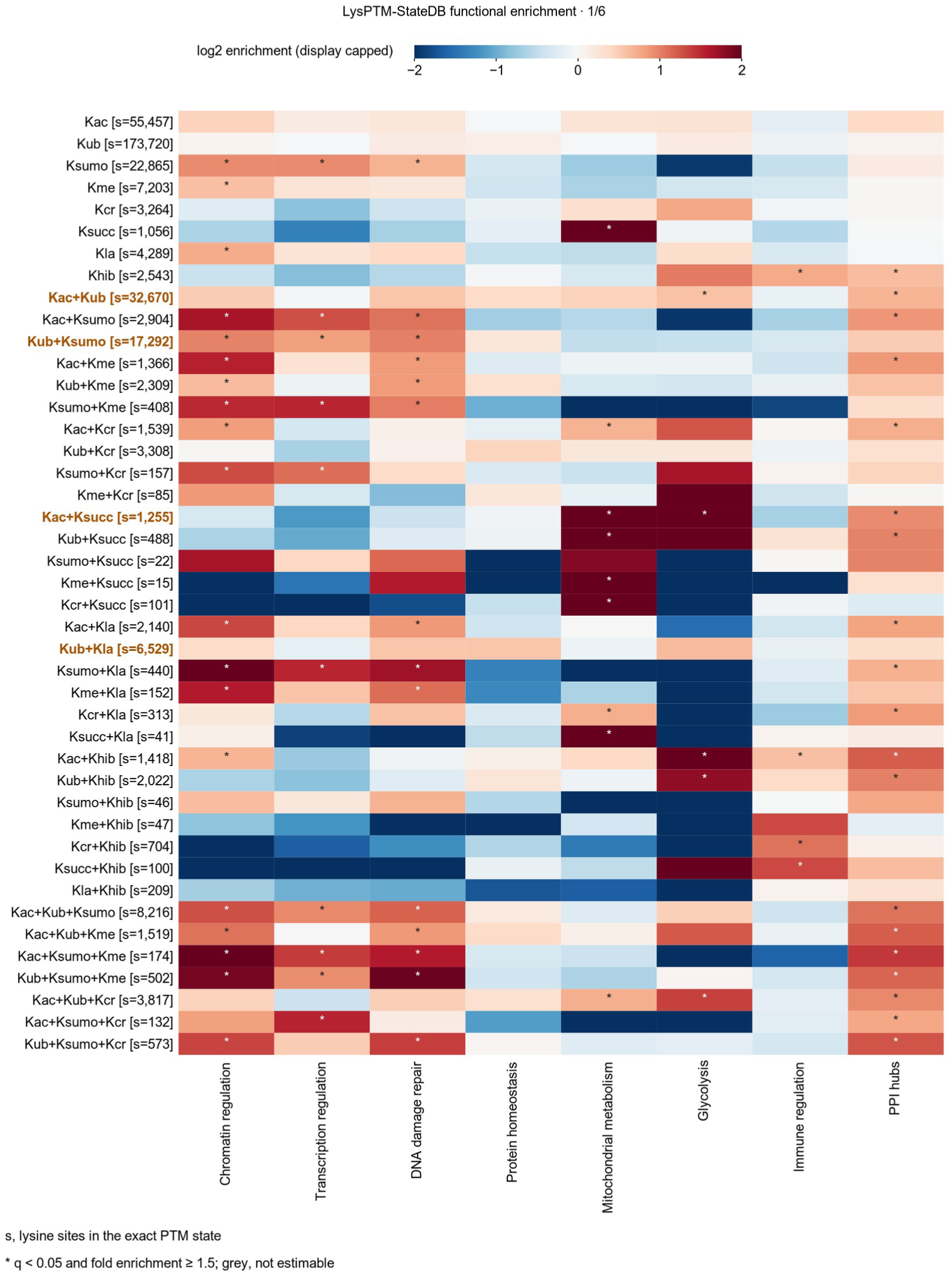
Functional enrichment of exact PTM state combinations (part 1 of 6). Extended Data Fig. 4 and Supplementary Figs. 9–13 show successive portions of the full matrix in the original state order. Rows are exact PTM state combinations, and s indicates the number of lysine sites in the combination. Enrichment was calculated using deduplicated proteins as the statistical unit. Columns represent chromatin regulation, transcriptional regulation, DNA damage repair, protein homeostasis, mitochondrial metabolism, glycolysis, immune regulation and protein–protein interaction hubs, in that order. Colours show log₂ fold enrichment, clipped at −2 and 2. Asterisks indicate q < 0.05 and fold enrichment ≥ 1.5. Grey indicates values that could not be estimated. Site counts (s) and protein counts used in the test represent different quantities. Co-listed states do not establish simultaneous occupancy on the same molecule.

**Extended Data Fig. 5.**
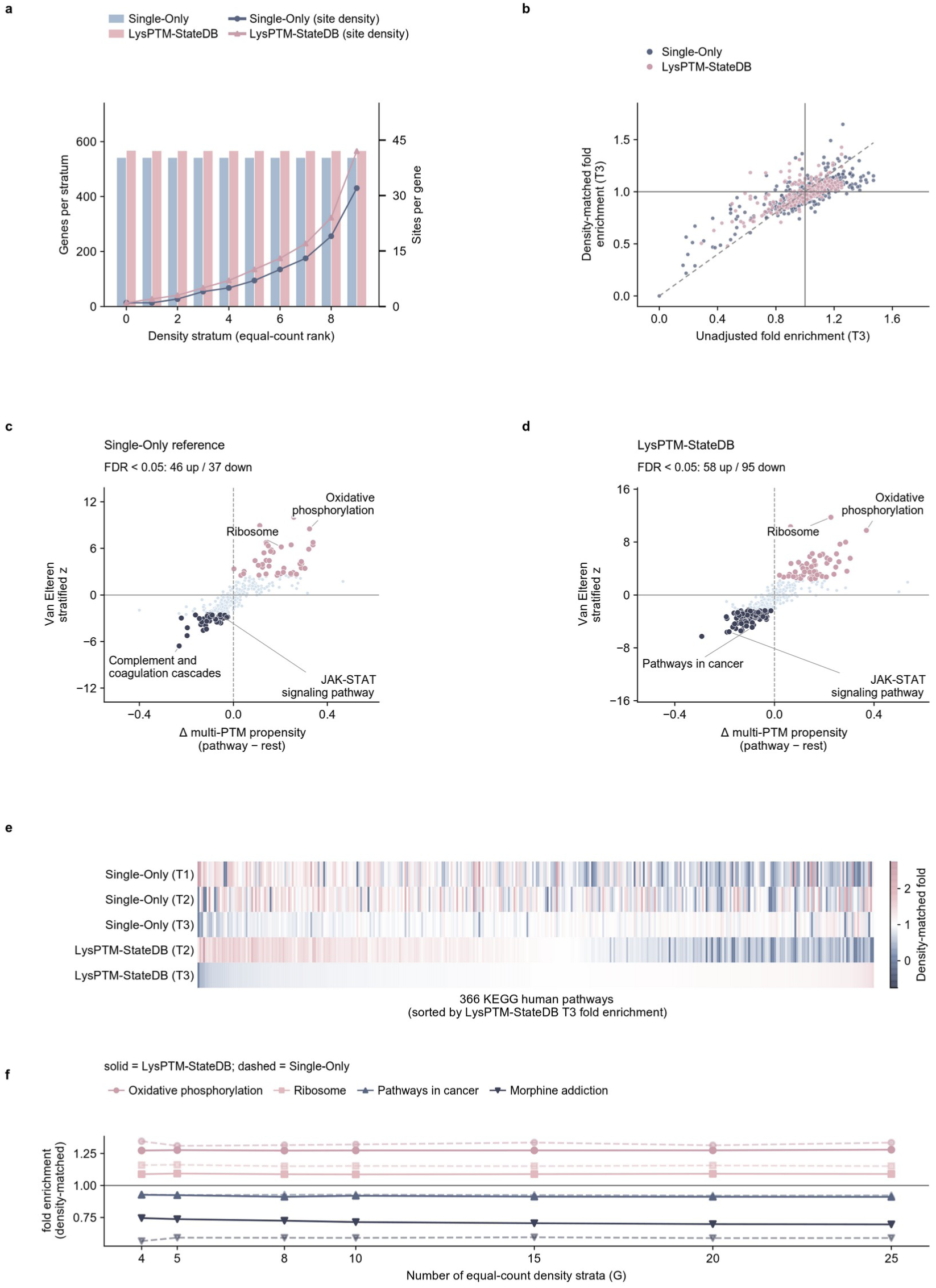
Density matching to adjust for confounding by observation depth. **a**, Gene counts and site densities after equal-count rank stratification by the number of observed sites per gene. **b**, Unadjusted and density-matched fold enrichment in T3. **c, d**, Differences in pathway-level propensity for multiple modifications for Single-Only and LysPTM-StateDB, respectively. The x axis shows the difference between pathway genes and other genes, and the y axis shows the stratified Van Elteren z statistic. We detected 46/37 and 58/95 pathways with increased/decreased propensity, respectively (FDR < 0.05). **e**, Density-adjusted enrichment for 366 human KEGG pathways across five database–tier combinations, ordered by T3 fold enrichment in LysPTM-StateDB. **f**, Sensitivity of effects for oxidative phosphorylation, ribosome, pathways in cancer and morphine addiction at G = 4, 5, 8, 10, 15, 20 or 25 site-density strata. Solid and dashed lines show LysPTM-StateDB and Single-Only, respectively.

**Extended Data Fig. 6.**
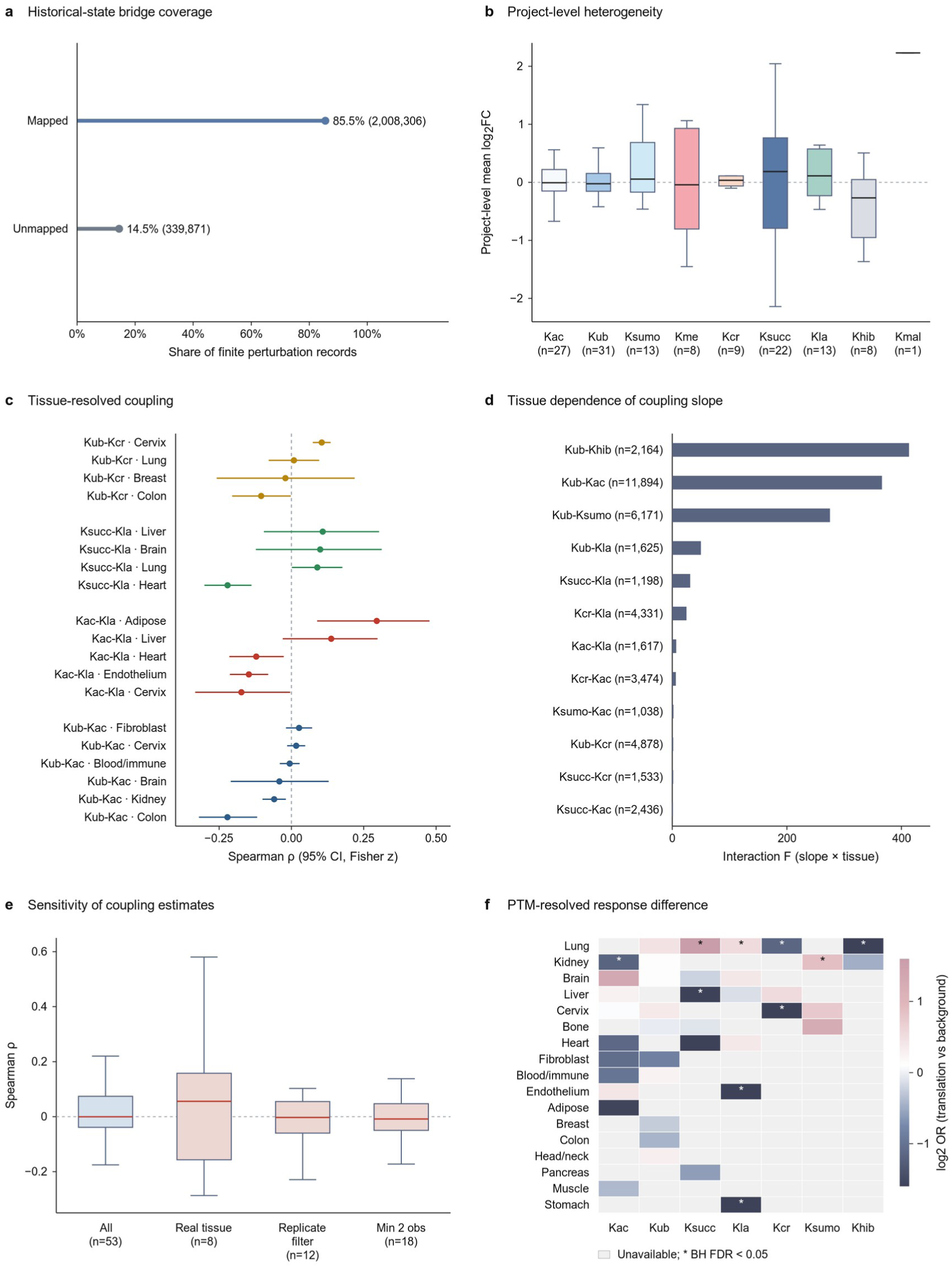
Perturbation site mapping, project-level distributions and tissue-level coupling. **a**, Of 2,348,177 records with finite effects, 2,008,306 (85.5%) mapped to state catalogue site keys and 339,871 (14.5%) did not. **b**, Distributions of project-level mean log₂FC for each PTM, with the number of projects in parentheses. **c**, Nineteen tissue-level coupling estimates for the four PTM pairs with the broadest shared tissue coverage. Line segments show 95% CIs from the Fisher z transformation. **d**, OLS tissue × slope interaction F statistics for 12 PTM pairs, including non-significant comparisons. The numbers in parentheses indicate shared sites. **e**, Tissue-level coupling estimates under four definitions: all units (53), bona fide tissues (8), filtering for replication across projects (12) and at least two observations (18). **f**, Perturbation-response differences between translational machinery genes and the background across 17 tissues and seven PTM types. Colours show log₂ ORs, asterisks indicate Benjamini–Hochberg FDR < 0.05 and the key identifies unevaluable entries. In b and e, boxes show the interquartile range, the central line is the median and whiskers extend to the farthest observations within 1.5 times the interquartile range. Outliers are omitted. **c–f**, Tissue-level aggregation across projects is interpreted separately from within-experiment coupling in Fig. 6a.

**Extended Data Fig. 7.**
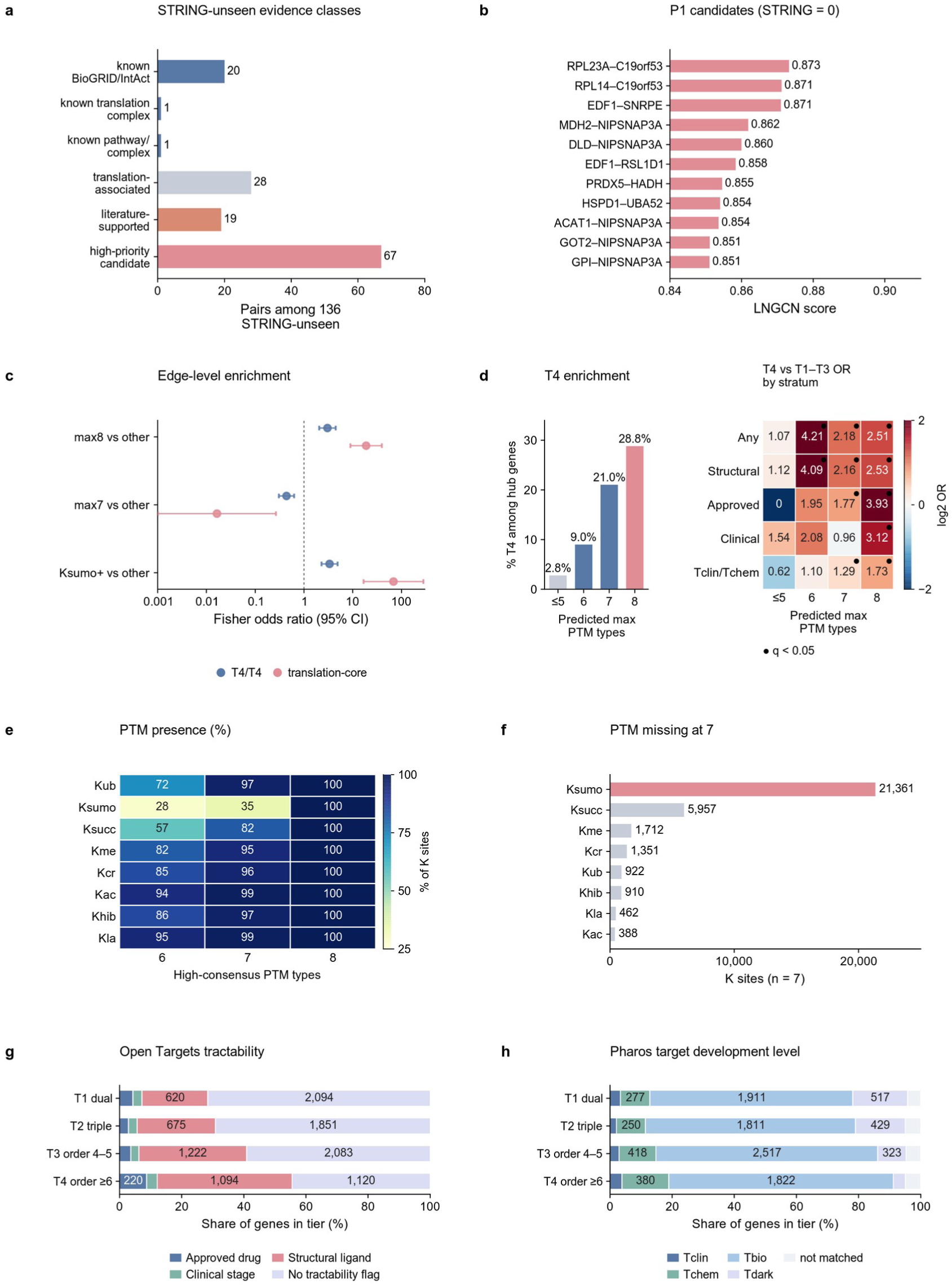
External evidence for HCIN, predicted multiplicity and druggability. **a**, Evidence groups for 136 candidates not recovered by STRING: 20 pairs supported by BioGRID or IntAct, one known translation complex, one known pathway or complex, 28 translation-associated pairs, 19 supported by literature co-mentions and 67 high-priority candidates. **b**, Eleven P1 candidates with STRING score = 0 ranked by LNGCN score. **c**, ORs (95% CIs) for T4/T4 and translation-core enrichment among max8, max7 and Ksumo⁺ edges relative to the remaining HCIN edges. **d**, The left panel shows the T4 proportion in each predicted maximum multiplicity stratum. The right panel shows druggability ORs for T4 relative to T1–T3 within each stratum (log₂ colour scale, black dots indicate q < 0.05). Fisher’s exact tests were performed within strata without repeating observation-depth matching. **e**, Proportion of each PTM among lysines with six, seven or eight high-confidence predicted modification types. **f**, Counts of the single missing PTM among sites with seven predicted types, including 21,361 sites without predicted Ksumo. **g**, Composition of Open Targets druggability categories across T1–T4 hubs. **h**, Composition of Pharos target development levels across the same tiers, with unmatched entries shown separately. Hub tiers T1, T2, T3 and T4 denote two, three, four to five and at least six modification types, respectively. These tiers are defined separately from the gene-burden strata in Fig. 5.

**Extended Data Fig. 8.**
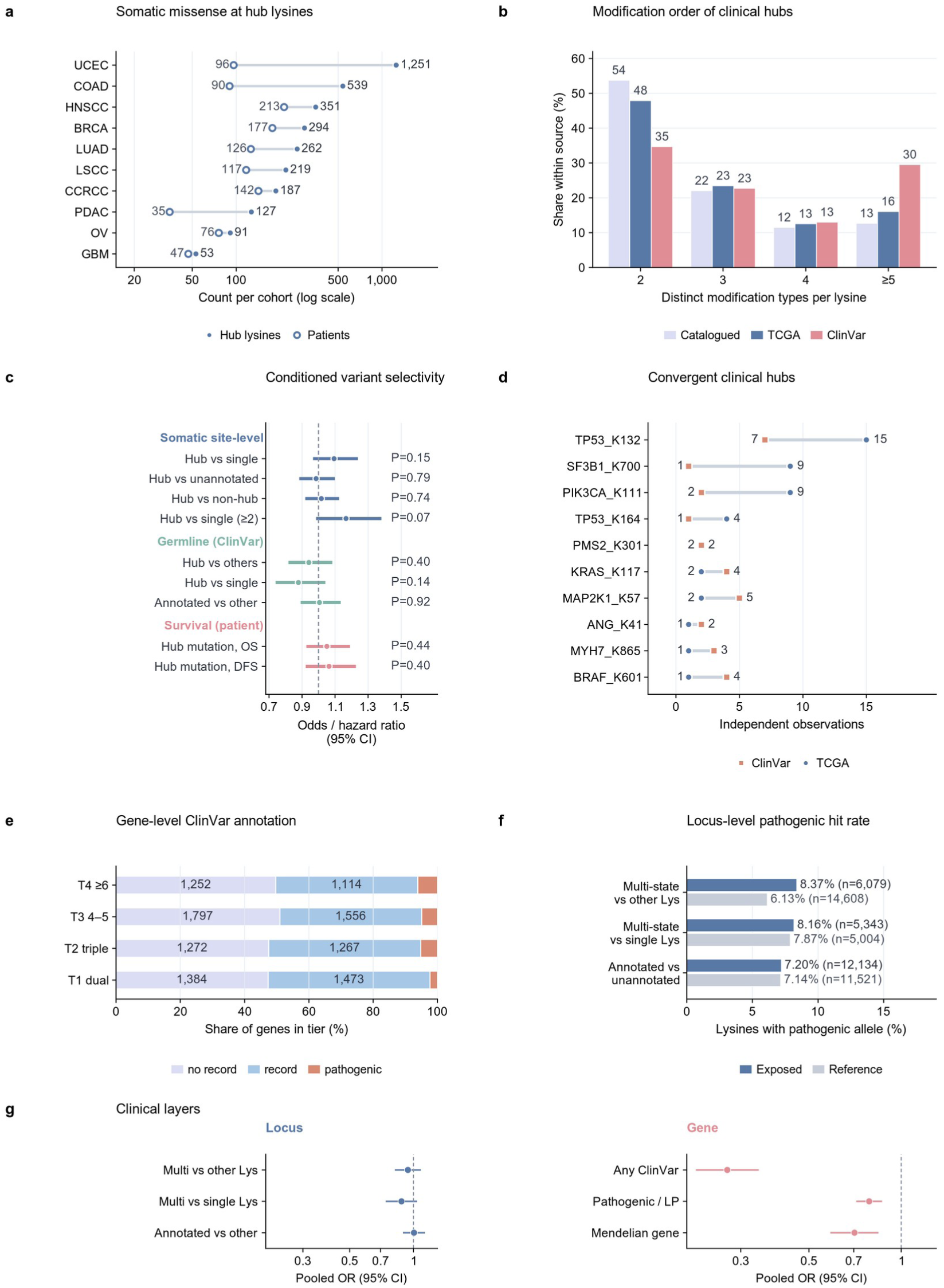
Somatic and germline clinical variants at multi-modification hubs. **a**, Numbers of hub lysines carrying missense mutations and of patients in ten TCGA cohorts, shown separately on a logarithmic x axis. Cohort counts were not summed to estimate a unique total. **b**, Within-source distribution of hub modification order for the catalogue, TCGA and ClinVar. **c**, Conditional site-level variant selectivity and associations with patient survival. Line segments show 95% CIs for ORs or hazard ratios (HRs). Grouping and P values are shown in the panel. **d**, Candidate sites supported by both TCGA and ClinVar and the observation counts for each source. **e**, Composition of ClinVar annotation categories for T1–T4 hub genes, with tiers defined as in Extended Data Fig. 7. **f**, Fractions of lysines carrying pathogenic alleles: multi-state versus other, 8.37% versus 6.13% (n = 6,079 and 14,608); multi-state versus single-state, 8.16% versus 7.87% (n = 5,343 and 5,004); annotated versus unannotated, 7.20% versus 7.14% (n = 12,134 and 11,521). n is the number of sites in each comparison. **g**, Pooled ORs (95% CIs) estimated separately at the site and gene levels. The gene-level analysis showed no enrichment for pathogenic variants in T4. The analyses map DNA variants to PTM catalogue annotations and do not directly measure PTM occupancy in patients.

